# A mechanistic model of EML4::ALK and ErbB signalling crosstalk predicts variant-specific sensitivity to inhibitor combinations

**DOI:** 10.64898/2026.12.17.774775

**Authors:** Yu Muramatsu, Josephina Sampson, Marco Ruscone, Richard Bayliss, Mariko Okada

## Abstract

The EML4::ALK oncogenic fusion is a key driver in 5-7% of non-small cell lung cancers (NSCLC), with variants 1 (V1) and 3 (V3) together accounting for around 80% of cases. Clinically, V3 is associated with more aggressive disease and poorer responses to ALK tyrosine kinase inhibitors (TKIs). Drug resistance in EML4::ALK NSCLC arises either through mutations in the ALK kinase domain or through rewiring of signalling cascades by reactivation of receptor tyrosine kinases (RTKs), notably ErbB family receptors. These variants assemble into cytoplasmic condensates acting as signalling platforms, locally concentrating signalling adaptors to increase signalling efficiency. Critically, the biophysical properties of these condensates are variant-dependent, and V1 and V3 differ in their downstream pathway dependencies. To examine how these variants differ in signal pathway adaptation under ALK inhibition, we constructed a mathematical model incorporating ALK-ErbB signalling crosstalk and condensate-mediated adaptor sequestration via interactions of Shc and PI3K. Despite substantial parameter uncertainty arising from modelling based on limited viability data, the model robustly reproduced the stronger dependency on PI3K/AKT signalling in V3 and on RAS/ERK signalling in V1. The two variants accordingly differed in which inhibitor combinations were predicted to be most effective, with RAS/ERK-directed combinations favoured in V1 and combinations spanning both RAS/ERK and PI3K/AKT pathways in V3. Both variants, however, showed high predicted drug sensitivity to combinations involving Shc, supporting its role as a central adaptor shared by ALK and ErbB. Notably, removing condensate-mediated adaptor sequestration from the model did not affect the downstream pathway dependencies of V1 and V3, although the ranking of individual combinations changed. Overall, our findings highlight the value of variant-specific combination strategies for overcoming drug resistance in EML4::ALK NSCLC.

**Author summary:** About 5-7% of non-small cell lung cancers (NSCLC) carry the EML4::ALK fusion gene. ALK inhibitors are currently the first-line treatment for ALK-positive NSCLC patients; however, differential responses have been observed among the variants. These variants also assemble into cytoplasmic condensates with variant-dependent properties, locally concentrating signalling adaptors to increase signalling efficiency, which may affect drug sensitivity. Here, we developed a mathematical model to describe the signalling pathway choice and inhibitor vulnerabilities. The model was trained on dose-response cell viability data for each variant, including single-agent inhibition and combinations of ALK inhibition with inhibitors targeting ErbB1/ErbB2/3, MEK, or AKT. We retained an ensemble of parameter sets and evaluated predictions across all of them. The model robustly recapitulated a stronger dependency on RAS/ERK signalling in V1 and on PI3K/AKT signalling in V3, consistent with previous studies, and predicted variant-specific responses targeting these two pathways. Notably, both variants showed high predicted drug sensitivity to combinations involving Shc, supporting its importance as a central adaptor protein in signalling. Overall, our model defines EML4::ALK variant pathway choice and predicts combinatorial strategies that could help overcome drug resistance in ALK-positive NSCLC.

## Introduction

EML4::ALK-driven non-small cell lung cancers (NSCLC) are highly dependent on constitutive ALK activity, which drives downstream signalling cascades including RAS/ERK, PI3K/AKT and JAK/STAT for cancer progression and survival (1, 2). Since the discovery of EML4::ALK fusion as a key molecular driver of NSCLC, potent ALK tyrosine kinase inhibitors (TKIs) have been developed, including alectinib, brigatinib, lorlatinib and neladalkib (2–4). These agents have transformed clinical outcome of ALK-positive NSCLC patients, prolonging survival (5). While these therapies have been beneficial in the majority of ALK-positive NSCLC patients, a subset of patients responds poorly, and ultimately acquire resistance to the current ALK-TKIs (3).

At the molecular level, more than 15 EML4::ALK variants have been identified, all encoding fusion proteins that self-associate through the EML4 moiety to activate ALK constitutively (1, 3, 6, 7). The most common variants, V1 and V3, assemble into cytoplasmic condensates that act as platforms for downstream signalling, in a manner dependent on an active ALK kinase conformation (1, 3, 6, 7). V1 and V3 differ in condensate properties as well as in signalling output, therapeutic sensitivity and metastatic potential, suggesting that variant-specific signalling may influence the evolution of bypass resistance.

Resistance to ALK-TKIs arises through two broad classes of mechanism. The mutations within the ALK kinase domain that reduce drug binding are classified as “on-target” mechanisms, whereas ALK-independent mechanisms, including reactivation of other receptor tyrosine kinases (RTKs), are classified as “off-target” mechanisms (3). In both cases, these drug-resistance mechanisms allow cancer cells to evade ALK inhibition by rewiring downstream signalling pathways. A range of alternative RTKs, including MET, IGF-1R and AXL, as well as downstream integrators such as SHP2, can restore PI3K/AKT, RAS/ERK and JAK/STAT signalling in ALK-inhibited cells (3, 8, 9). Several of these resistance mechanisms arise without recurrent genomic alterations, indicating that cancer cells reprogram signalling by remodelling dynamic protein networks.

Among these adaptive resistance responses, reactivation of ErbB2/3 receptor signalling is one of the most frequently reported mechanisms in both clinical and cellular studies (10–13). ALK-inhibited cells show increased phosphorylation of EGFR/ErbB1, ErbB2 and ErbB3, sustaining proliferative signalling through the ErbB axis (12–14). Critically, this bypass engages the same RAS/ERK and PI3K/AKT pathways that EML4::ALK itself drives, so ALK and ErbB signalling converge rather than act independently.

Such convergence is difficult to capture with experimental approaches alone, which cannot readily quantify the dynamics of signal redistribution or explore the full space of inhibitor combinations. Mathematical modelling has been applied extensively to signalling crosstalk and drug resistance (15–17); however, mathematical modelling in ALK-positive NSCLC has focused on pharmacokinetic/pharmacodynamic descriptions (18) and on the evolutionary dynamics of resistance at the population level (19). To our knowledge, no mechanistic model describes EML4::ALK signalling itself. Capturing ALK-ErbB crosstalk in a variant-specific manner therefore requires a systems-level approach capable of predicting responses to drug combinations.

In this study, we therefore developed a systems-level approach to describe the signalling adaptations underlying drug persistence in EML4::ALK-driven cancer cells. We built a mathematical model of ALK-ErbB crosstalk in which EML4::ALK condensates and membrane-bound ErbB receptors compete for shared signalling adaptors. The model was calibrated against published drug-response data (14) and used to ask how this competition shapes signal flow through the RAS/ERK and PI3K/AKT pathways in the two most common EML4::ALK variants, V1 and V3.

The model predicted that V1 depends more strongly on RAS/ERK signalling, consistent with the reported RAS/ERK dependency of V1 (1), whereas V3 is more sensitive to PI3K/AKT inhibition. Notably, Shc emerged as a common target in both variants, suggesting that this adaptor is central to switching dependencies between the two cascades. Together, our model accounts for differential drug sensitivity between EML4::ALK variants and predicts combination treatments that may help overcome drug resistance in a variant-specific manner.

## Results

### Generation of mathematical EML4::ALK signalling model

A number of studies have provided experimental information about the signalling pathways regulated by EML4::ALK in NSCLC (1, 14). The most frequently studied variant is EML4::ALK V1, while little is known about the signalling cascades of other variants such as variant 3 (1, 2, 10). Given the structural and clinical differences between the two most frequent variants V1 and V3 (20), we aimed to develop a mathematical signalling model that describes these differences and predicts drug sensitivities for each variant.

EML4::ALK has been reported to sequester signalling adaptors, such as GRB2 and SOS1, into condensates, thereby suppressing signal transduction from membrane-localised ErbB receptors (21) (Fig 1A). The model therefore describes the dynamic distribution of signalling adaptors between EML4::ALK cytoplasmic condensates and membrane-bound ErbB2/3 receptors, and their contribution to activation of the RAS/ERK and PI3K/AKT cascades. Accordingly, the model was formulated such that the binding of activated ErbB to adaptors decreased, through a Hill function, as the amount of adaptor-bound activated ALK increased (see Method section). This formulation represents the release of sequestered adaptors following ALK inhibition and the resulting increase in compensatory signalling from ErbB to the RAS/ERK and PI3K/AKT pathways, which control cell viability (Fig 1B).

**Fig 1.**
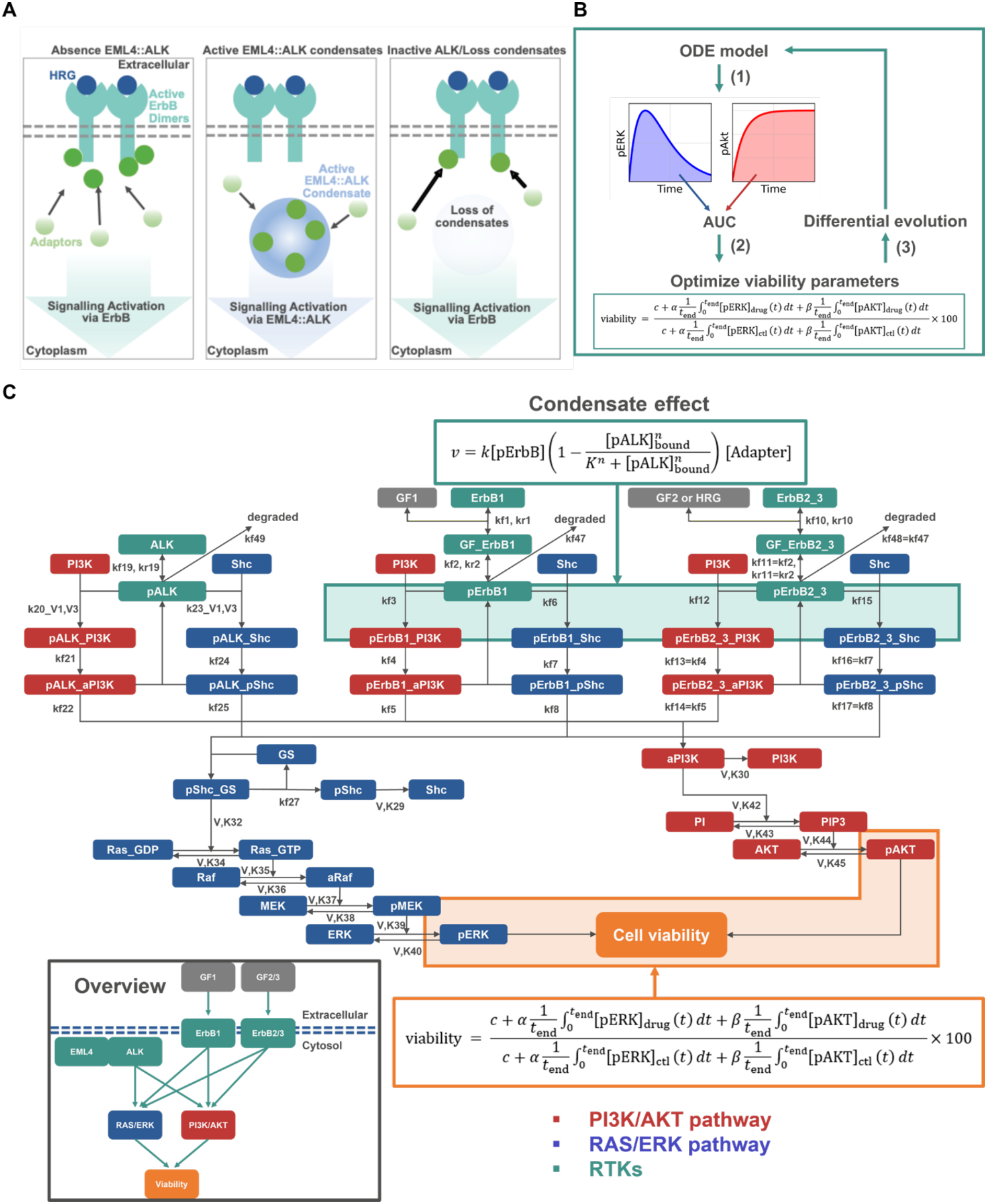
**Model construction of EML4::ALK.**(**A**) ErbB receptors recruit adaptor proteins to the membrane and transmit signals. When the EML4::ALK oncofusion protein is present, it forms condensates and recruits those adaptors to facilitate downstream signalling. An ALK inhibitor dissolves the condensates, allowing the adaptors to transmit ErbB signalling again. (**B**) The nested optimization procedure consisted of the following steps: (1) an initial population of parameters was generated for differential evolution, and ODEs were solved for each candidate parameter set; (2) the cell viability parameters were optimized to minimize the objective function; and (3) the minimized objective function value was returned to the differential evolution algorithm. (**C**) The scheme of the EML4::ALK and ErbB signalling network. Cytosolic EML4::ALK and membrane-bound ErbB receptors (with growth factors, GF) are shown; the network highlights the crosstalk between RAS/ERK and PI3K/AKT pathways. The effect of EML4::ALK condensates on adaptor binding to ErbB receptors is represented by the equation shown at the top. Cell viability is calculated from the time-integrated ERK and AKT activities using the equation shown at the bottom.

The resulting model comprises the EGFR/ErbB1, ErbB2/3, ALK, ERK and AKT pathways, formulated as a system of ordinary differential equations (ODEs) and calibrated to the viability data from cell lines endogenously expressing each variant: H3122, harbouring EML4::ALK V1, and H2228, harbouring V3. EGFR/ErbB1 or ErbB2/3 receptors were assumed to be activated by extracellular growth factor (GF1) and GF2 or HRG, respectively, whereas ALK was assumed to be constitutively active independently of external stimulation (Fig 1C).

To represent variant-specific signalling characteristics, four parameters were allowed to differ between V1 and V3: the initial amount of ErbB receptors, the parameter controlling adaptor sequestration by the EML4::ALK condensate, and the rate constant for ALK-adaptor binding. All other reaction-rate constants were shared between the two variants. Differences between the variants were thus represented by variant-specific parameter values. Cell viability was represented as a linear combination of the time-integrated AKT and ERK activities. Overall, the model describes the crosstalk signalling of a shared adaptor sequestration between the cytoplasmic EML4::ALK and ErbB-membrane bound receptors.

### Model fitting to variant-specific drug-response data

Experimental data obtained in a previous study by Sampson et al (14) were used to estimate the unknown parameters in the model (reaction rate constants, initial concentrations, inhibition constants, and others). As training data, cell viability measurements were used from the H3122 and the H2228 cell lines, following treatment with single drugs or combinations of erlotinib (EGFR inhibitor), sapitinib (inhibitor of EGFR and ErbB2/3), lorlatinib (ALK inhibitor), U0126 (MEK inhibitor), AKT VIII (AKT inhibitor), and heregulin (ligand for ErbB3). To distinguish the actions of the two ErbB inhibitors, the model uses two variables, EGFR/ErbB1 and ErbB2/3, which are inhibited by erlotinib and sapitinib, respectively.

The greater dependence of V3 cells on ErbB2/3-related signalling, as suggested by these experimental drug-response data (14), was represented phenomenologically by allowing the initial ErbB2/3 abundance to differ between the variants. Importantly, no variant-specific assumption was introduced regarding preferential dependence on either the RAS/ERK or PI3K/AKT pathway. Thus, the relative ERK- and AKT-pathway dependencies predicted for V1 and V3 emerged from parameter estimation using the drug-response data rather than being imposed a priori through the model structure. The fitted model was then used to predict drug sensitivities for each variant.

Model parameters were estimated by minimizing the difference between the simulated and experimentally measured cell-viability values. Because the parameters used to convert signalling outputs into cell viability directly influence the model output, they were estimated using a nested optimization procedure separate from the estimation of the ODE parameters (Fig 1B). Details of the objective functions and optimization algorithms are provided in the Methods section.

To account for the difficulty of uniquely determining parameters from the available experimental data, parameter estimation was independently repeated 50 times using differential evolution with different random seeds (22). Parameter search ranges were defined according to parameter type, and parameter estimation was performed within these ranges in log space, as described in Methods. Of the resulting parameter sets, only those achieving an RMSE (Root Mean Squared Error) below 14 were retained for subsequent analyses. This threshold was chosen empirically to exclude parameter sets with exceptionally poor fits. Although the independently estimated parameter sets provided comparably good fits to the training data (Fig 2A and 2B, S1 Fig), the estimated values differed substantially among the sets (S2 Fig). Notably, under the AKT-inhibitor condition, the drug-response difference between variants was large in both the experimental data and the simulation (Fig 2B).

**Fig 2.**
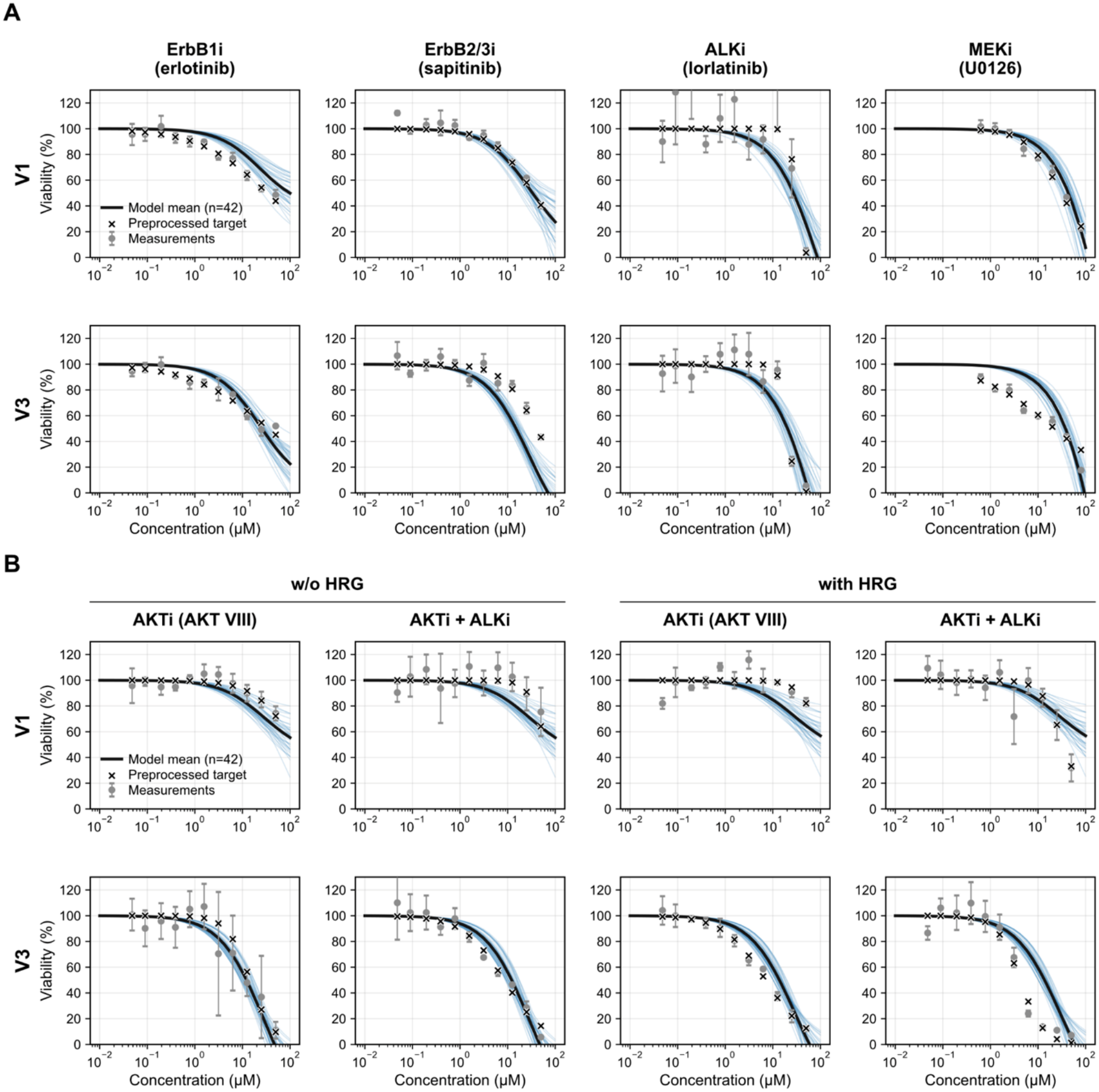
**Fitting of drug dose-response in EML4::ALK V1 and V3.**(**A**) Fitting results for single drugs as indicated. Gray dots represent the experimental data, and black crosses indicate the preprocessed data, i.e., the points on the logistic curves fitted to the experimental data that were used as training targets. Blue lines represent the simulation results; light lines correspond to individual parameter sets, and the black line represents their mean. The vertical axis indicates cell viability, and the horizontal axis indicates inhibitor concentration. (**B**) Fitting results under AKT (AKT VIII) and ALK inhibition conditions in the presence or absence of heregulin (HRG). Experimental data was obtained from Sampson et al (14).

**S1 Fig.**
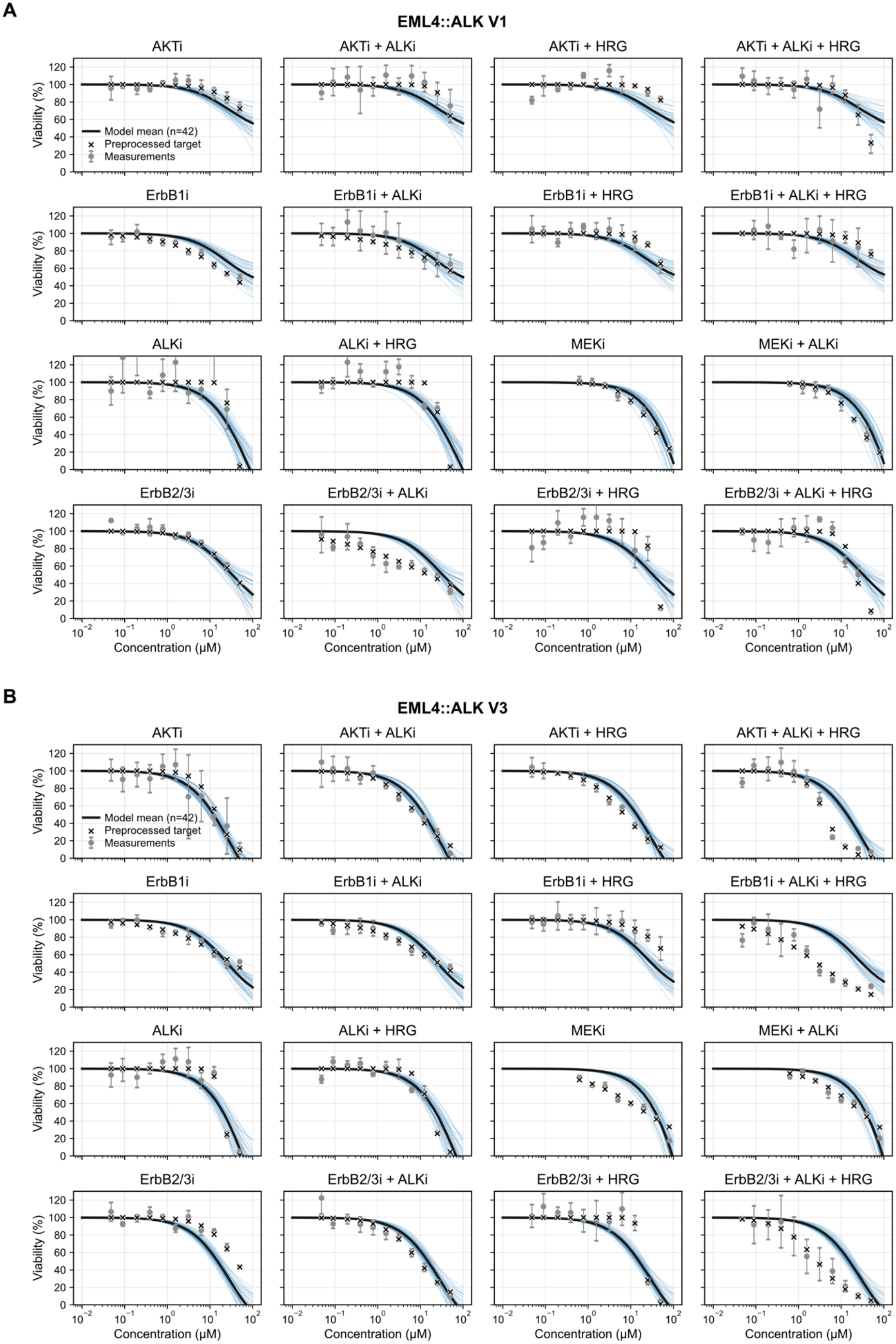
Fitting of drug response curves for all experimental conditions. (**A** and **B**) Fitting results for all drug-response curves used for parameter estimation. Gray dots represent the experimental data, while black crosses indicate the preprocessed data, i.e., the points on the logistic curves fitted to the experimental data that were used as training targets. Blue lines represent the simulation results; light lines correspond to individual parameter sets, and the black line represents their mean. The vertical axis indicates cell viability, and the horizontal axis indicates inhibitor concentration.

**S2 Fig.**
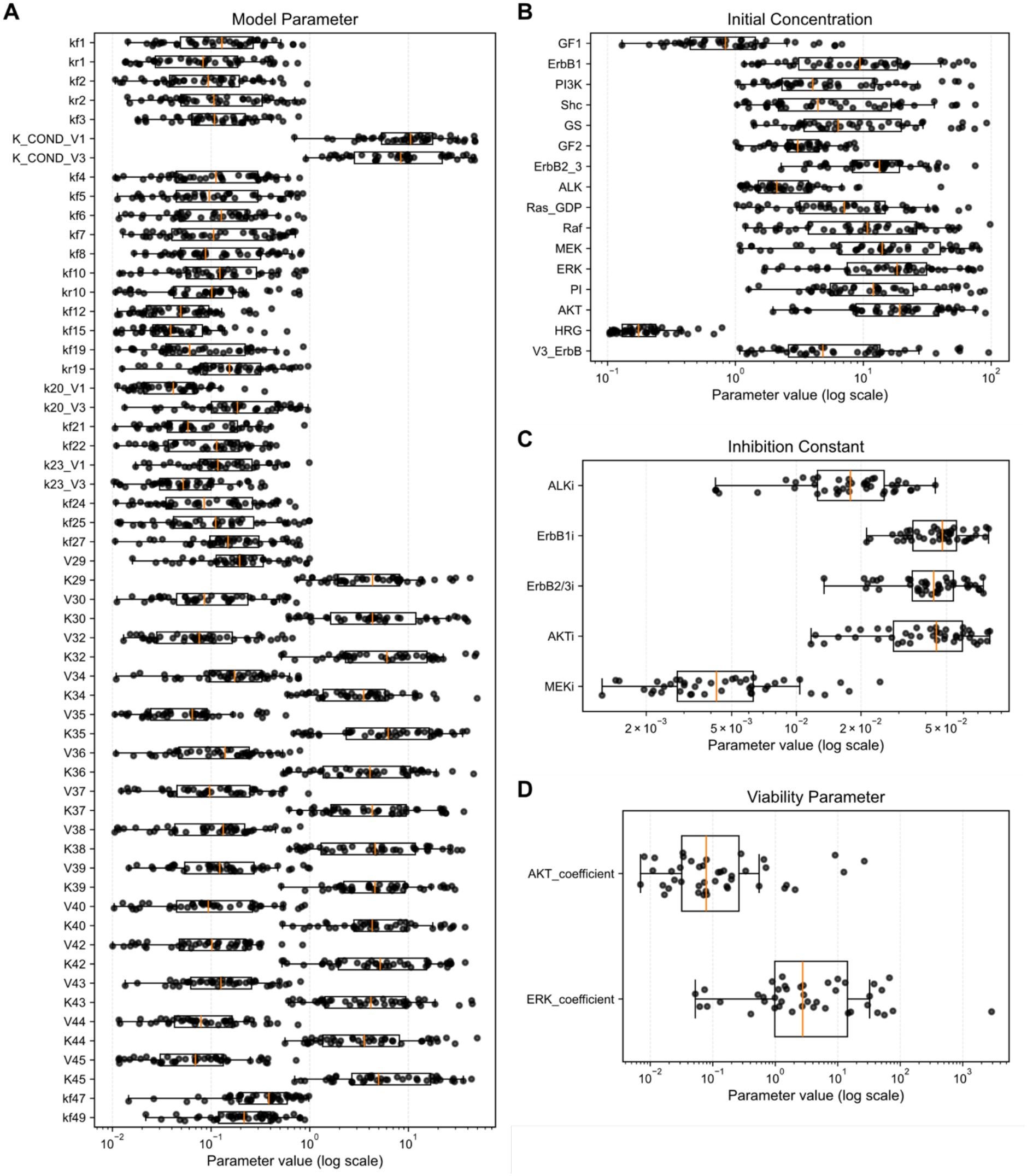
**Distributions of estimated parameters.**(**A, B, C** and **D**) Distributions of 42 independently estimated parameter sets. The x-axis shows parameter values on a logarithmic scale. (**A**) Model parameters, including kinetic rate constants. (**B**) Initial concentrations. (**C**) Inhibition constants. (**D**) Parameters related to cell viability.

**S3 Fig.**
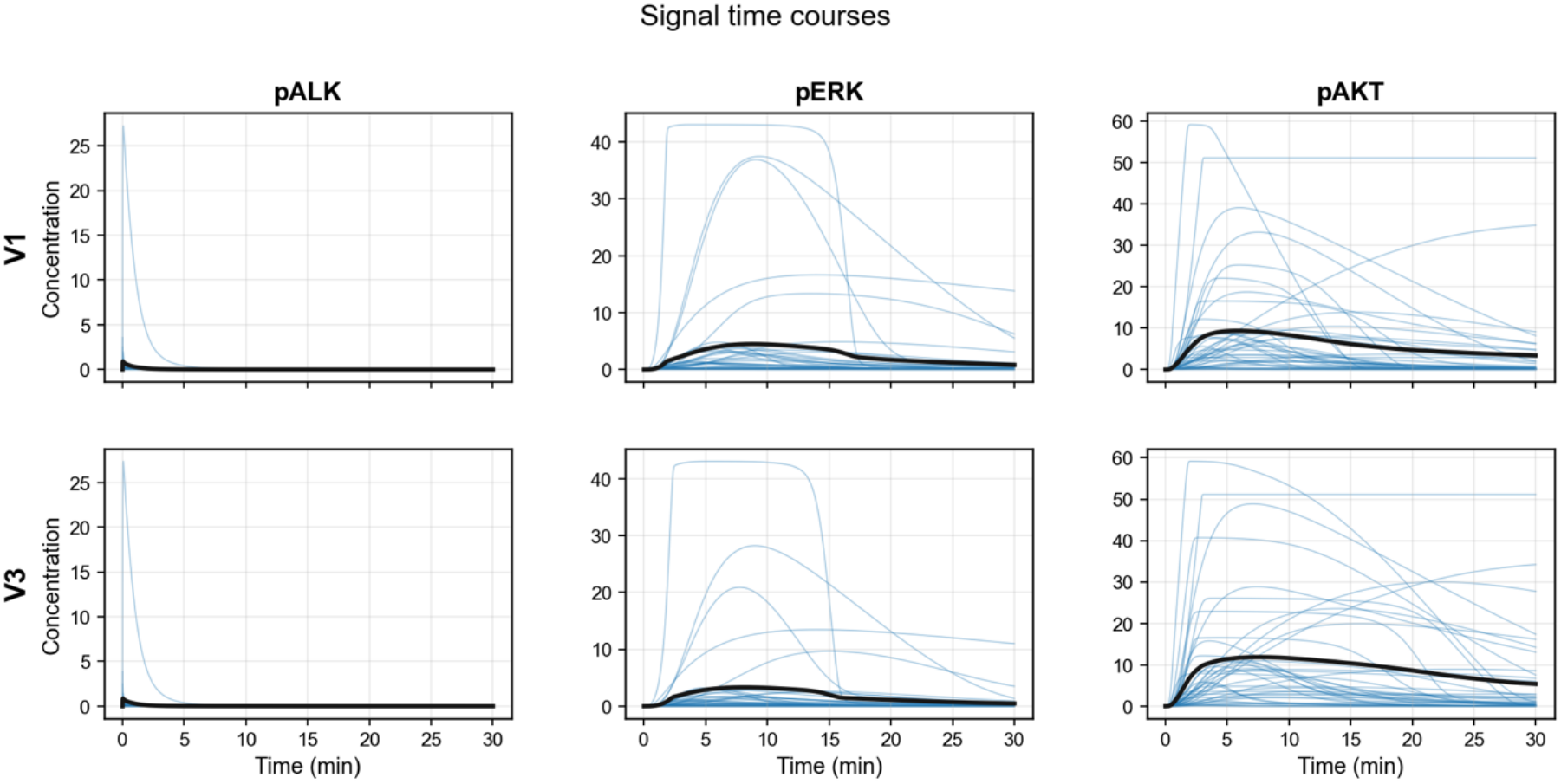
**Time courses of protein concentrations in the model.**Time-dependent changes in the concentrations of pALK, pERK, and pAKT for each variant. The x-axis represents time, and the y-axis represents protein concentration. Light blue lines correspond to individual parameter sets, whereas the black line represents the mean across parameter sets.

The simulated signalling dynamics prior to conversion into cell viability also varied substantially across parameter sets (S3 Fig). Thus, the individual parameters could not be uniquely identified from the cell-viability data alone. To reflect this uncertainty, all parameter sets satisfying the fitting criterion were retained, and subsequent analyses were performed across this ensemble.

We noted that, despite this variability, some common features were observed among the estimated parameters. Importantly, consistent variant-specific relationships were apparent, with the ALK-PI3K binding constant higher in V3 (k20) and the ALK-Shc binding constant higher in V1 (k23) (S2A Fig). Since Shc couples ALK to the RAS/ERK cascade, this implies stronger ERK-pathway coupling in V1. Previous experimental studies have suggested that signalling from V3 to the ERK pathway is weaker than that from V1 (1, 14), and the estimated parameter relationships were consistent with this observation.

Among the initial concentrations, the estimated values for ALK tended to be slightly lower than those for the other signalling mediators (S2B Fig). The distributions of the estimated inhibition constants for ALK and MEK inhibitors tended to be lower than those for the EGFR, ErbB2/3 and AKT inhibitors (S2C Fig). The parameters representing the contributions of ERK and AKT signalling to cell viability showed distinct distributions, with a lower viability coefficient for AKT (S2D Fig).

### Reaction flux differences between variants

To further characterise variant-specific signalling, we compared reaction fluxes under untreated conditions and following 80% ALK inhibition (Fig 3A and 3B). Under untreated conditions, ALK-associated reactions leading to PI3K activation showed higher fluxes in V3, whereas those leading to Shc activation showed higher fluxes in V1. These patterns were consistent with the variant-specific ALK-adaptor binding parameters described above. Under both conditions, the V3/V1 flux ratios for ErbB-associated reactions were closer to 1 than those for ALK-associated reactions, indicating smaller variant differences in ErbB signalling. Following ALK inhibition, the relative flux differences between variants became more pronounced in ALK-associated reactions while the direction of the downstream differences was maintained, with higher fluxes in V3 for the PI3K/AKT pathway and in V1 for the RAS/ERK pathway.

**Fig 3.**
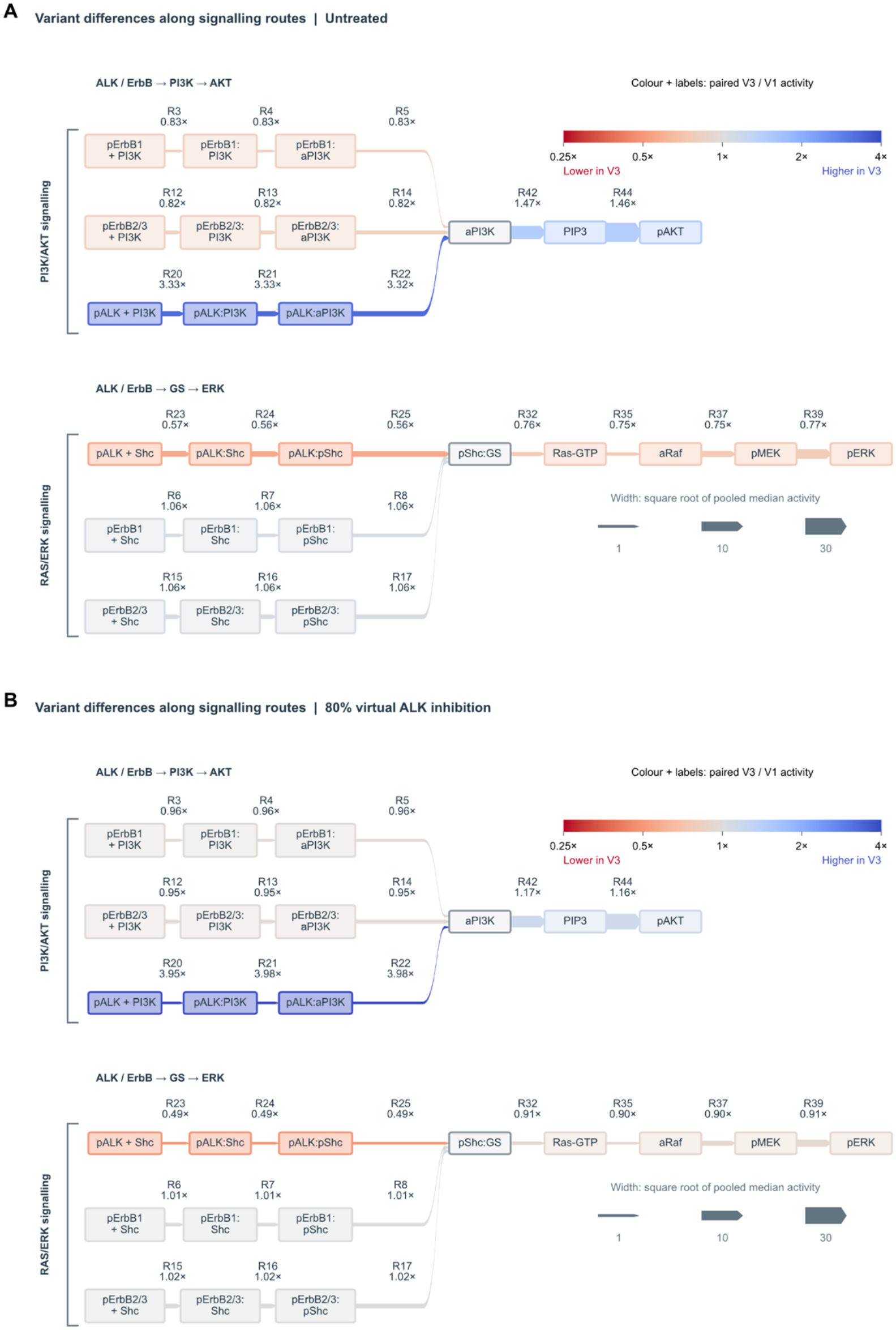
Comparison of time-integrated reaction fluxes between EML4::ALK variants V1 and V3. Reaction activities along the PI3K/AKT and RAS/ERK pathways are shown under (**A**) untreated conditions and (**B**) 80% ALK inhibition. Reaction activity was quantified as the time integral of the absolute reaction rate. For each reaction, line width represents the median activity obtained by pooling values from both variants across all parameter sets, with square-root scaling. V3/V1 activity ratios were calculated separately for each parameter set, and the median ratio across parameter sets is represented by line colour and indicated beside each reaction. Blue and red indicate higher activity in V3 and V1, respectively, with a neutral colour indicating a ratio of 1. See Methods for detailed definitions and calculation procedures.

To assess whether these differences persisted at the level of signalling output, we further compared the time-integrated protein concentrations between V1 and V3 for each parameter set (Fig 4A). Although the absolute integral values varied substantially, several variant-specific trends were shared across the fitted models. PI3K-bound pALK, including complexes with PI3K and aPI3K, was higher in V3 for most parameter sets, whereas Shc-bound pALK, including complexes with Shc and pShc, tended to be higher in V1. Similarly, the integrated pAKT concentration tended to be higher in V3, whereas the integrated pERK concentration tended to be higher in V1. Thus, these variant-specific relationships appear robust to the parameter uncertainty described above.

**Fig 4.**
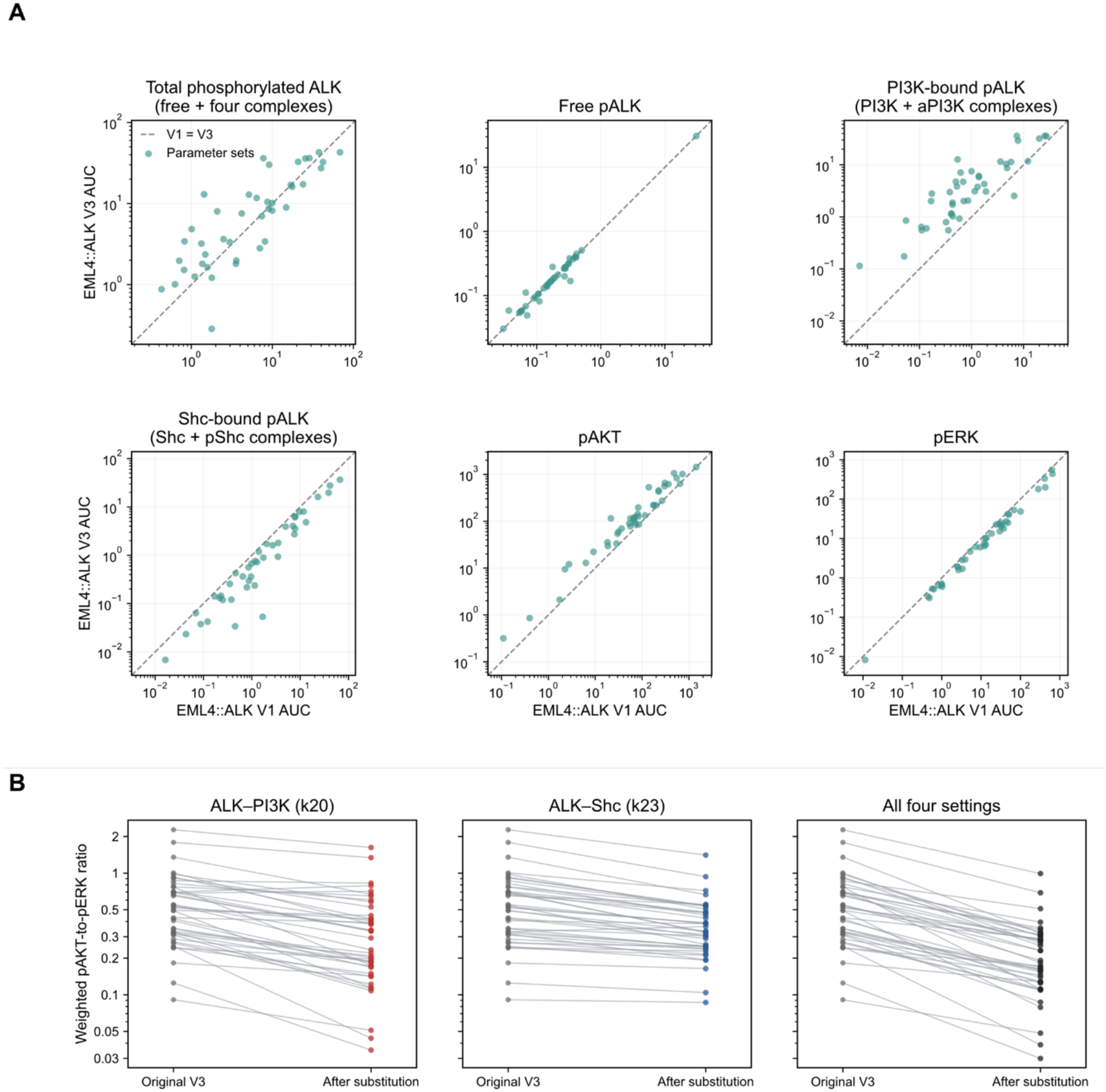
**Variant-specific protein levels and contributions of pAKT and pERK to predicted cell viability.**(**A**) Time-integrated protein levels for each parameter set are plotted for EML4::ALK V1 and V3, with V1 values on the x-axis and V3 values on the y-axis. Both axes are shown on logarithmic scales, and the dashed diagonal line represents V1 = V3. Points below the diagonal indicate higher values in V1, whereas points above the diagonal indicate higher values in V3. Total phosphorylated ALK represents the sum of free pALK and the four adaptor-bound pALK complexes. PI3K-bound pALK includes pALK bound to either PI3K or activated PI3K, whereas Shc-bound pALK includes pALK bound to either Shc or phosphorylated Shc. (**B**) Effect of replacing V3-specific settings with their V1 counterparts on the weighted pAKT-to-pERK ratio. Each signal was averaged over 30 min without HRG stimulation or target inhibition and multiplied by its fitted coefficient in the cell viability model before the ratio was calculated. Each comparison starts from the original V3 settings. From left to right, the substitutions replace the ALK-PI3K binding rate (k20), the ALK-Shc binding rate (k23), or all four variant-specific settings. The last comparison also replaces K in the condensate equation and removes the V3-specific increase in initial ErbB2/3 abundance. Each line connects the paired predictions for one of the 42 fitted parameter sets on a common logarithmic scale.

To test whether differences in ALK–adaptor binding contributed to this signalling pattern, we replaced either the ALK–PI3K binding rate constant (k20) or the ALK–Shc binding rate constant (k23) in V3 with its V1 value (Fig 4B). For each untreated simulation, we weighted the time-averaged pAKT and pERK signals by their respective coefficients in the viability model and divided weighted pAKT by weighted pERK. Compared with the original V3 setting, each single substitution shifted the signalling balance towards pERK in nearly all parameter sets. When all four variant-specific settings were replaced together to reproduce the V1 configuration, this shift towards pERK occurred in all parameter sets. We next examined whether the predicted responses to inhibition also showed common qualitative trends across parameter sets.

### Predicted inhibition rankings differ between EML4::ALK variants

Using the parameter sets that satisfied the RMSE criterion described above, we simulated cell viability across all pairwise combinations of signalling targets. Predictions were made with and without 80% background ALK inhibition. To examine the dependence of the predicted responses on inhibition strength, each target was inhibited by either 10%, 50%, or 80% (Fig 5).

**Fig 5.**
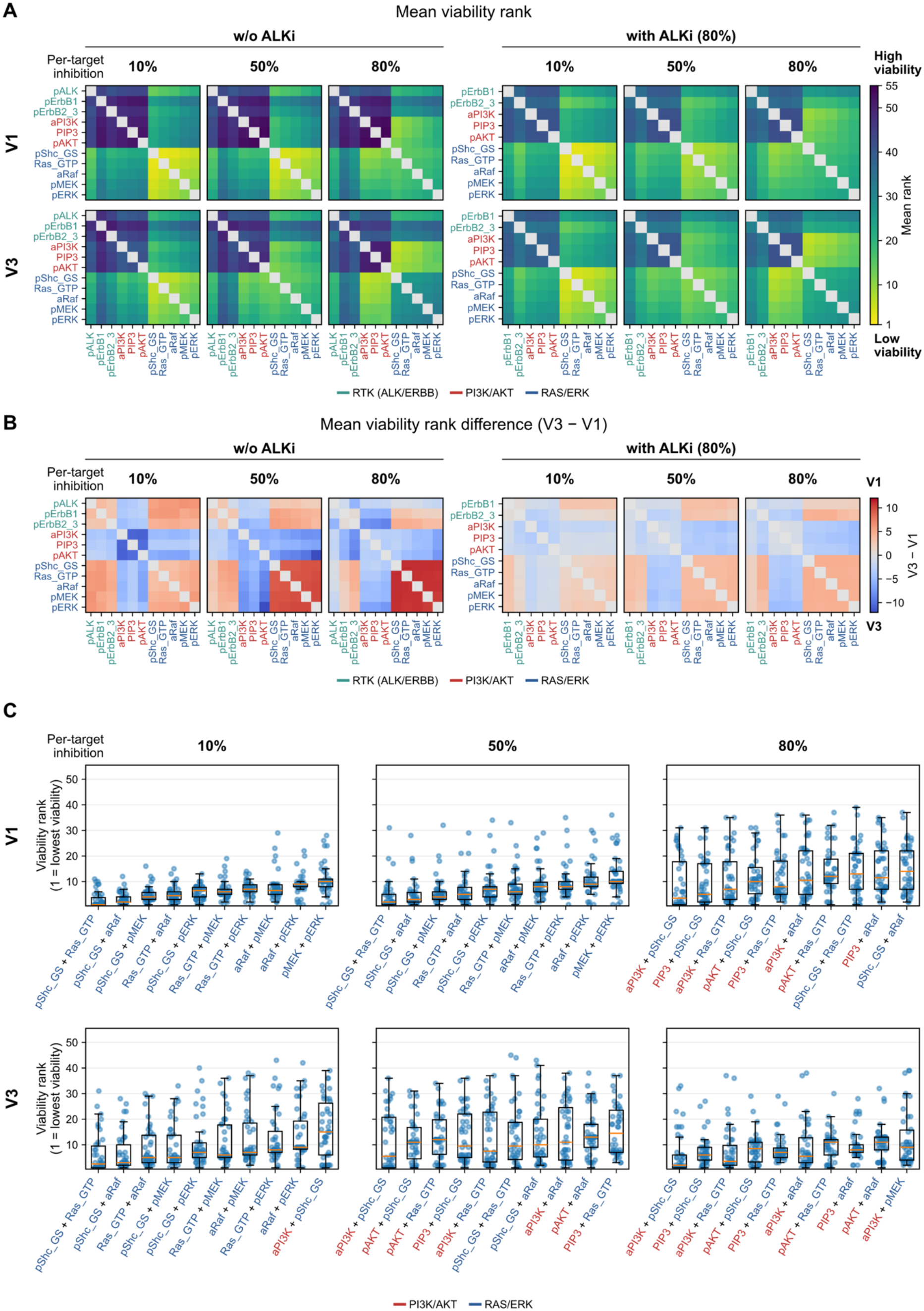
Drug response prediction using the constructed model for each EML4::ALK variant. Simultaneous inhibition of two signalling targets was simulated at 10%, 50%, and 80% inhibition per target. In conditions with background ALK inhibition, ALK was inhibited by 80%, while the two targets in each pair were both inhibited by 10 %, 50%, or 80%. In panels A and B, the left three columns show 10%, 50%, and 80% inhibition per target without background ALK inhibition. The right three columns show the same inhibition levels with background ALK inhibition. (**A**) Heatmaps showing drug response prediction results. Each row and column represents an inhibited protein, and each cell shows the predicted outcome when those two proteins are simultaneously inhibited. Colours indicate, averaged across all parameter sets, mean cell viability rank from low (yellow = 1) to high (blue = 55). Target label colours indicate the pathway or receptor group of each target: RTK (ALK/ERBB), PI3K/AKT, or RAS/ERK. (**B**) Heatmap showing, for each parameter set, the rank calculated for both V1 and V3, with the mean of (V3 rank minus V1 rank) plotted. Red indicates higher sensitivity in V1 for that combination, while blue indicates higher sensitivity in V3. (**C**) Plots showing, with rank on the vertical axis, each parameter set represented as a single dot for each inhibitor combination, displaying the 10 combinations with the lowest mean rank for each variant and inhibition level without background ALK inhibition.

The absolute scale of predicted cell viability differed among parameter sets, and our aim was to identify promising targets within the network, rather than to predict viability quantitatively. Inhibition effects were therefore evaluated using ranks rather than absolute values. For each parameter set, the target pair producing the lowest predicted cell viability was assigned rank 1, and the remaining pairs were ranked in increasing order of predicted cell viability.

Across all three inhibition strengths, combinations involving ErbB1, ErbB2/3, and AKT pathway targets ranked more highly with background ALK inhibition than without it (Fig 5A). In both variants, within-pathway comparisons showed that targets located further upstream in both the RAS/ERK and PI3K/AKT pathways tended to be ranked more highly (Fig 5A). Consistent with the drug-response curves (Fig 2A and 2B, S1 Fig), V3 ranked inhibition of the PI3K/AKT pathway more highly than V1, whereas V1 ranked inhibition of the RAS/ERK pathway more highly (Fig 5B).

When target pairs were sorted by mean rank, the composition of the top-ranked pairs changed with inhibition strength (Fig 5C). At 10% inhibition, combinations of two RAS/ERK pathway targets dominated in both variants, occupying all of the top 10 positions for V1 and nine for V3. At 50% inhibition, this pattern persisted in V1, where such combinations still filled all of the top 10, but in V3 only two remained, the rest combining targets from the two pathways. At 80% inhibition, cross-pathway combinations dominated in both variants, filling the entire top 10 for V3 and all but two positions for V1 (Fig 5C). The top-ranked combinations therefore shifted from within the RAS/ERK pathway toward spanning both pathways as inhibition strength increased, and this shift occurred at lower inhibition strength in V3 than in V1. Across all three strengths, combinations involving inhibition of Shc-GS (the Shc-GRB2-SOS complex) showed the best mean rank in both variants (Fig 5C).

Thus, although the composition of the top-ranked combinations varied with inhibition strength, two features were consistent: Shc-GS combinations ranked highly in both variants, and the greater RAS/ERK dependence of V1 and PI3K/AKT dependence of V3 was maintained.

We next examined how consistent these rankings were across parameter sets (Fig 6, S4 and S5 Figs). In V1 at 50% inhibition, combinations within the RAS/ERK pathway ranked highly in most parameter sets, and combinations with high or low mean ranks were generally consistent, with the greatest variability among those of intermediate rank (Fig 6A). In V3 at 50% inhibition, the parameter sets instead showed two broad patterns: one group preferentially ranked combinations targeting proteins of both the PI3K/AKT and RAS/ERK pathways, whereas the other preferentially ranked combinations targeting two proteins within the RAS/ERK pathway (Fig 6B).

**Fig 6.**
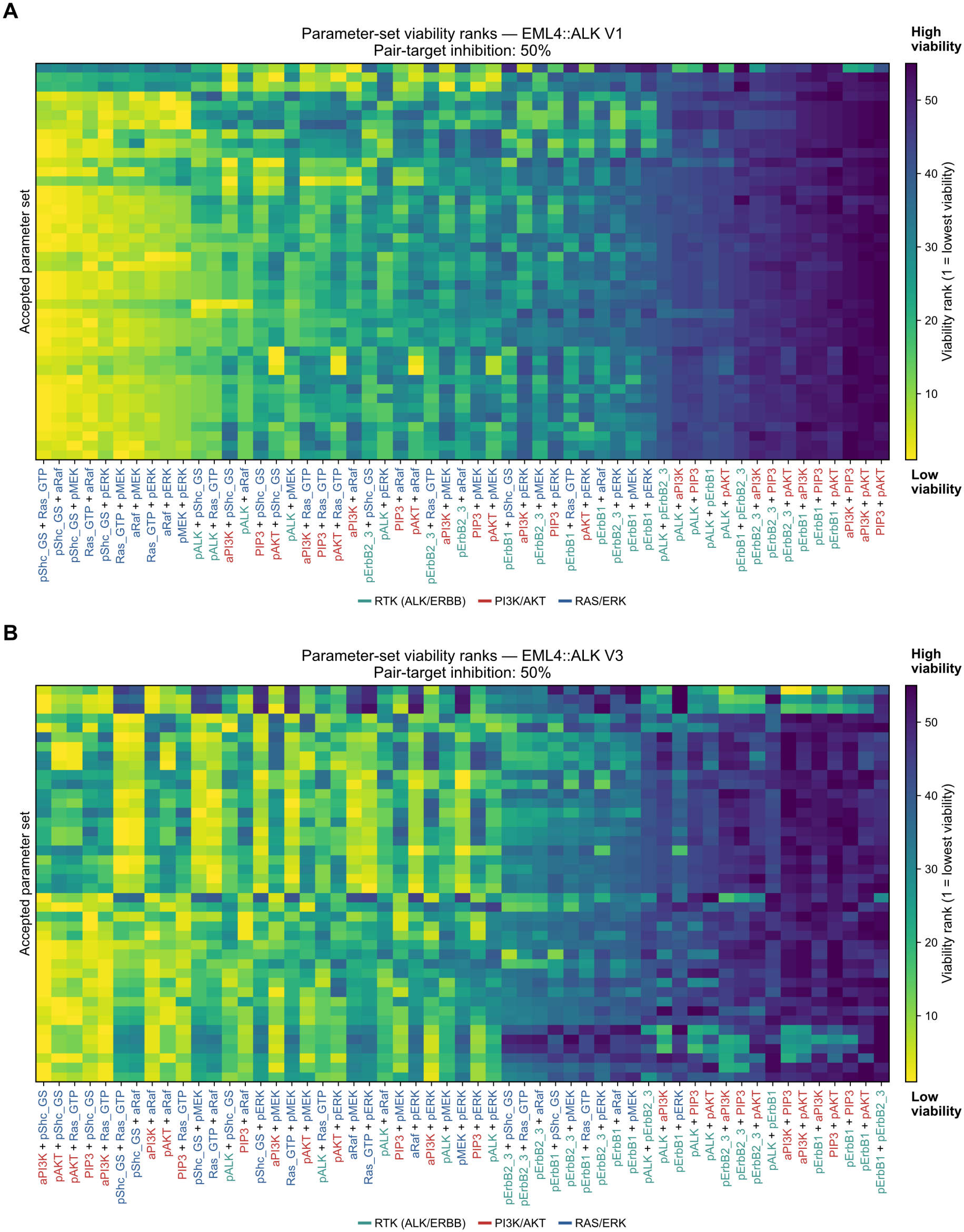
Drug response prediction for each parameter set in EML4::ALK variants. Heatmaps showing drug response prediction results for each parameter set for V1 (**A**) and V3 (**B**), with each target in a pair inhibited by 50%. Each row represents a parameter set, and each column represents the predicted outcome when two proteins are simultaneously inhibited. Columns are sorted by mean rank calculated across all parameter sets. Colours indicate how much cell viability can be reduced by inhibiting those protein combinations, expressed as rank. Colours closer to yellow indicate lower rank, meaning the model predicts high sensitivity to that protein combination. Target label colours indicate the pathway or receptor group of each target: RTK (ALK/ERBB), PI3K/AKT, or RAS/ERK.

**S4 Fig.**
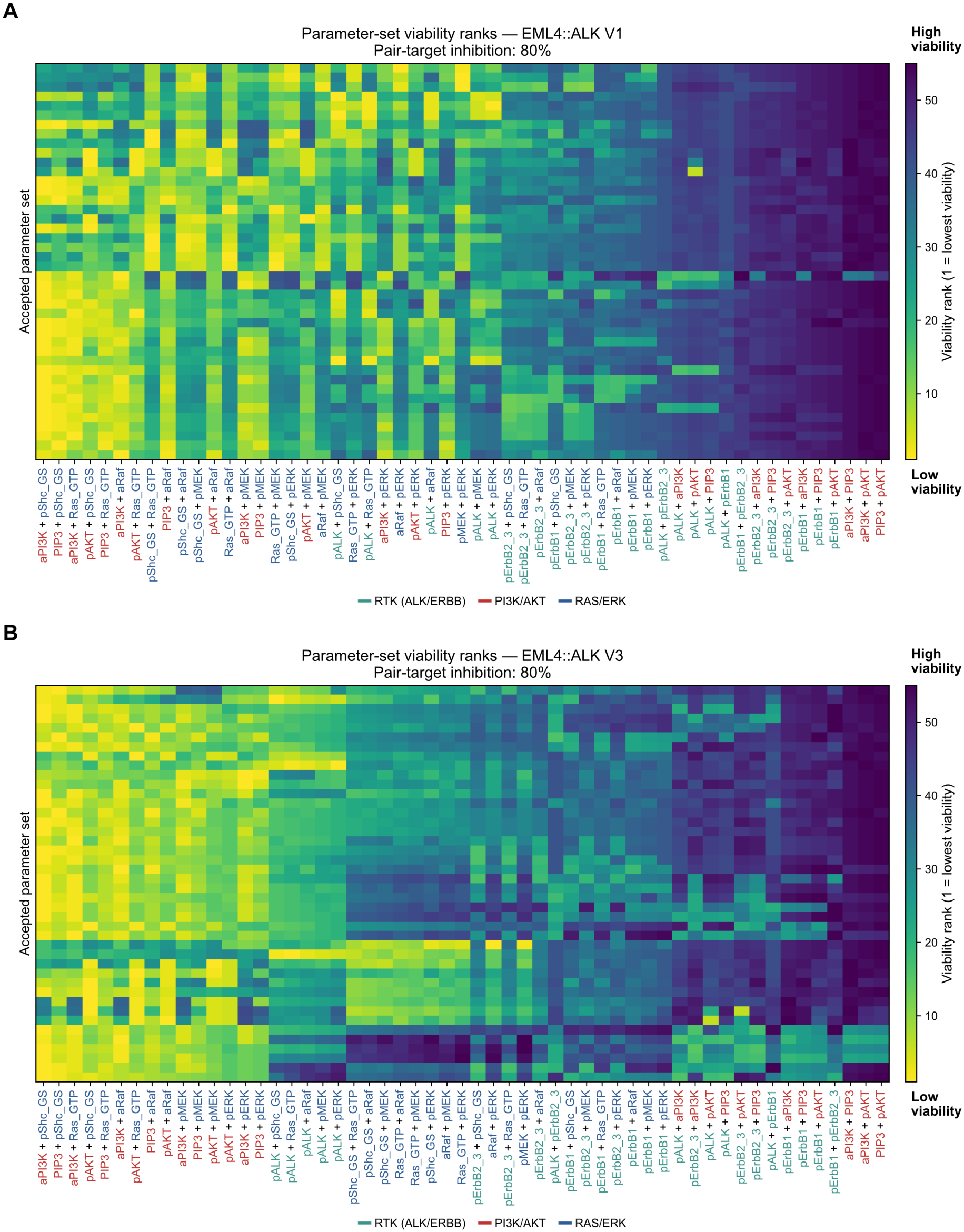
Drug response prediction for each parameter set under 80% inhibition per target. (**A** and **B**) Heatmaps showing drug response prediction results for each parameter set for V1 (**A**) and V3 (**B**), with each target in a pair inhibited by 80%. Each row represents a parameter set, and each column represents the predicted outcome when two proteins are simultaneously inhibited. Columns are sorted by mean rank calculated across all parameter sets. Colors indicate how much cell viability can be reduced by inhibiting those protein combinations, expressed as rank. Colors closer to yellow indicate lower rank, meaning the model predicts high sensitivity to that protein combination. Target label colours indicate the pathway or receptor group of each target: RTK (ALK/ERBB), PI3K/AKT, or RAS/ERK.

**S5 Fig.**
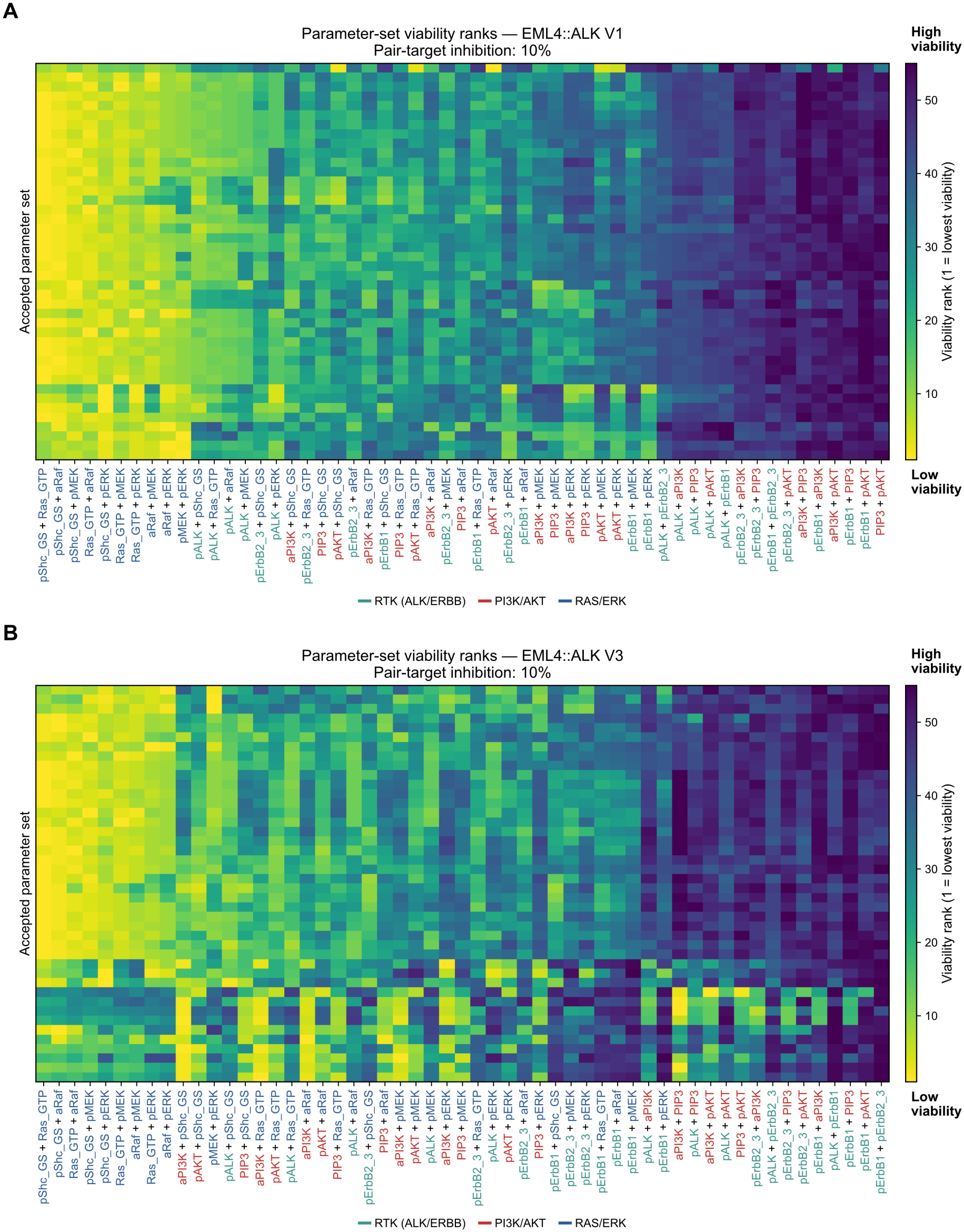
Drug response prediction for each parameter set under 10% inhibition per target. (**A** and **B**) Heatmaps showing drug response prediction results for each parameter set for V1 (**A**) and V3 (**B**), with each target in a pair inhibited by 10%. Each row represents a parameter set, and each column represents the predicted outcome when two proteins are simultaneously inhibited. Columns are sorted by mean rank calculated across all parameter sets. Colors indicate how much cell viability can be reduced by inhibiting those protein combinations, expressed as rank. Colors closer to yellow indicate lower rank, meaning the model predicts high sensitivity to that protein combination. Target label colours indicate the pathway or receptor group of each target: RTK (ALK/ERBB), PI3K/AKT, or RAS/ERK.

Although the variability in ranking across parameter sets was dependent on inhibition strength, combinations with low mean ranks in both variants remained consistent throughout (Fig 6, S4 and S5 Figs). Notably, in both variants the ALK + Shc-GS combination had the best mean rank among combinations involving a receptor tyrosine kinase-related target at three inhibition strengths (Fig 6, S4 and S5 Figs).

### Inhibition strength alters the relative advantage of within- and cross-pathway combinations

To examine these changes in pathway preference in more detail, we varied inhibition of each target from 5% to 95% (Fig 7A). We compared ERK–ERK (EE) pairs, comprising two RAS/ERK targets, with ERK–AKT (EA) pairs, comprising one RAS/ERK target and one PI3K/AKT target. For each parameter set and inhibition strength, we subtracted the lowest predicted viability among EE pairs from the lowest among EA pairs. Positive values favour EE pairs. This difference did not always vary monotonically with inhibition strength. In some parameter sets, it decreased approximately monotonically, whereas in others the relative advantage of EE combinations initially increased before declining at higher inhibition strengths. Despite these non-monotonic trajectories, the proportion of parameter sets in which EE combinations gave lower predicted viability decreased monotonically across the inhibition strengths examined in both variants. At every inhibition strength tested, the proportion of parameter sets favouring cross-pathway pairs was higher for V3 than for V1.

**Fig 7.**
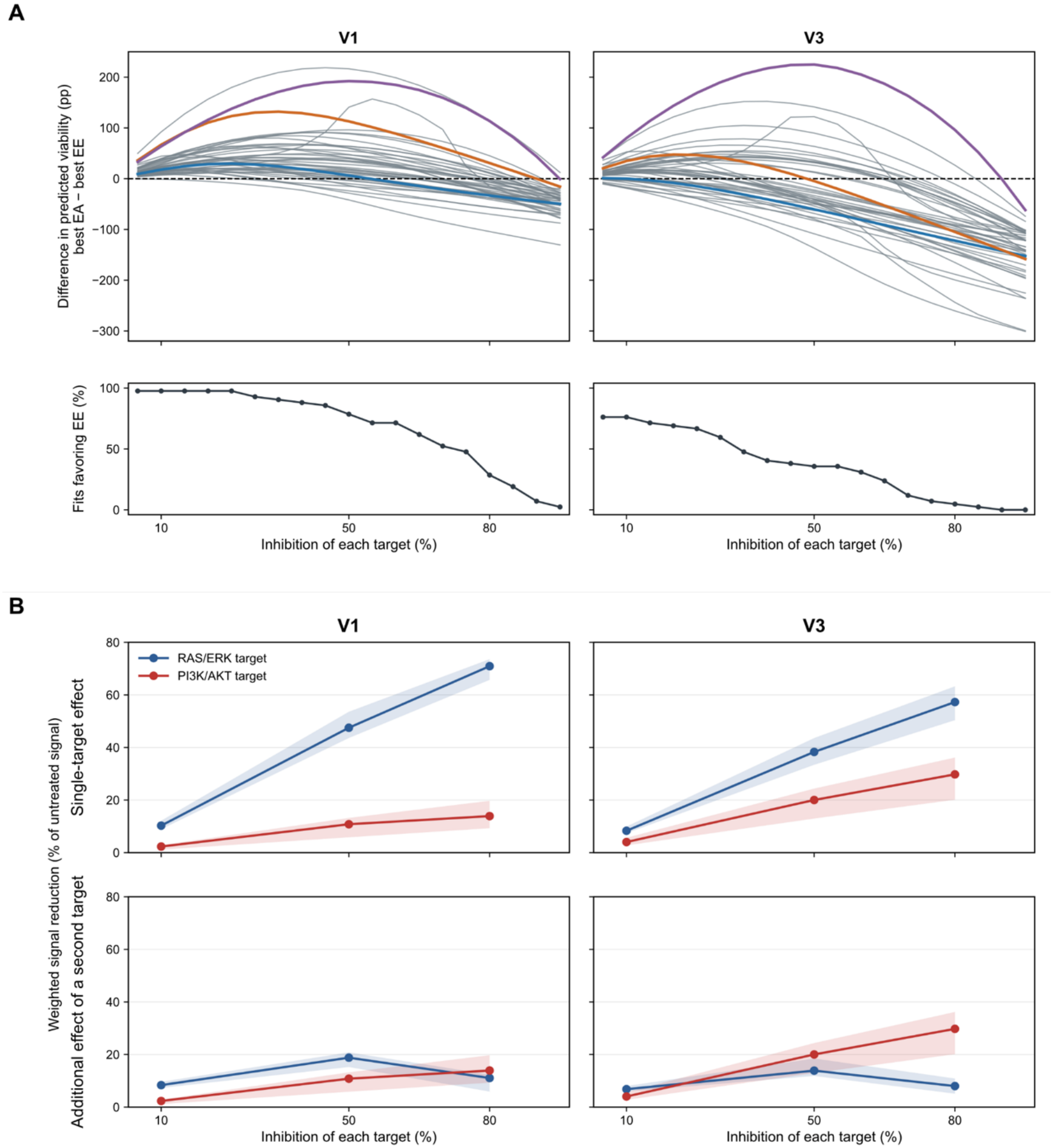
Effects of inhibition strength on pathway preference and the benefit of a second target. (**A**) For each parameter set, the lowest predicted viability among ERK-AKT (EA) pairs comprising one RAS/ERK target and one PI3K/AKT target was compared with the lowest among ERK-ERK (EE) pairs comprising two RAS/ERK targets. The upper plots show the difference between these minima (EA minus EE, in percentage points) as inhibition of each target increases from 5% to 95%. Each line represents one parameter set. Three curves are highlighted to illustrate distinct patterns of pathway preference as inhibition strength increases. The lower plots show the percentage of parameter sets in which the best EE pair gave lower predicted viability than the best EA pair. (**B**) At 10%, 50%, and 80% inhibition per target, the upper plots show the largest single-target effect within each pathway. For each parameter set, the most effective single RAS/ERK target was then held fixed. The lower plots show the largest additional effect obtained by adding a second target from either pathway on top of the most effective single RAS/ERK target for each parameter set. Effects are reductions in the weighted signal expressed as a percentage of the untreated signal. Lines and shaded bands show medians and interquartile ranges across parameter sets.

To further characterise the response to combined inhibition, we examined single-target effects and the additional effects of a second target at 10%, 50%, and 80% inhibition per target (Fig 7B). Effects were quantified as reductions in the weighted signal expressed as a percentage of the untreated signal. For each parameter set, we identified the largest single-target effect within each pathway. The median single-target effect was greater for RAS/ERK targets than for PI3K/AKT targets at all three inhibition strengths in both variants. We then held the best single RAS/ERK target fixed and compared the largest additional effects obtained by adding a second target from either pathway. In both variants, the median additional effect was greater for a second RAS/ERK target at 10% inhibition, whereas that of a PI3K/AKT target was greater at 80%. At 50% inhibition, the larger additional effect was obtained with a second RAS/ERK target in V1 and with a PI3K/AKT target in V3. The median additional effect of a second RAS/ERK target decreased from 50% to 80% inhibition, whereas that of a PI3K/AKT target increased.

Together, these analyses indicate that cross-pathway combinations become increasingly favoured as inhibition strength increases, although the magnitude of this advantage does not change monotonically.

### Shc is the most sensitive determinant of predicted viability in both variants

We also performed a local sensitivity analysis to examine how small perturbations in individual model parameters and initial concentrations affected predicted cell viability. Each quantity was varied independently by factors of 1.01 and 1/1.01, and the logarithmic sensitivity of cell viability was calculated as described in Methods. Among the model parameters, relatively large absolute sensitivities were observed for those associated with the RAS/ERK pathway in both variants (Fig 8A). Among the initial concentrations, Shc showed particularly large sensitivities in both variants (Fig 8B), consistent with its high ranking as a drug combination target.

**Fig 8.**
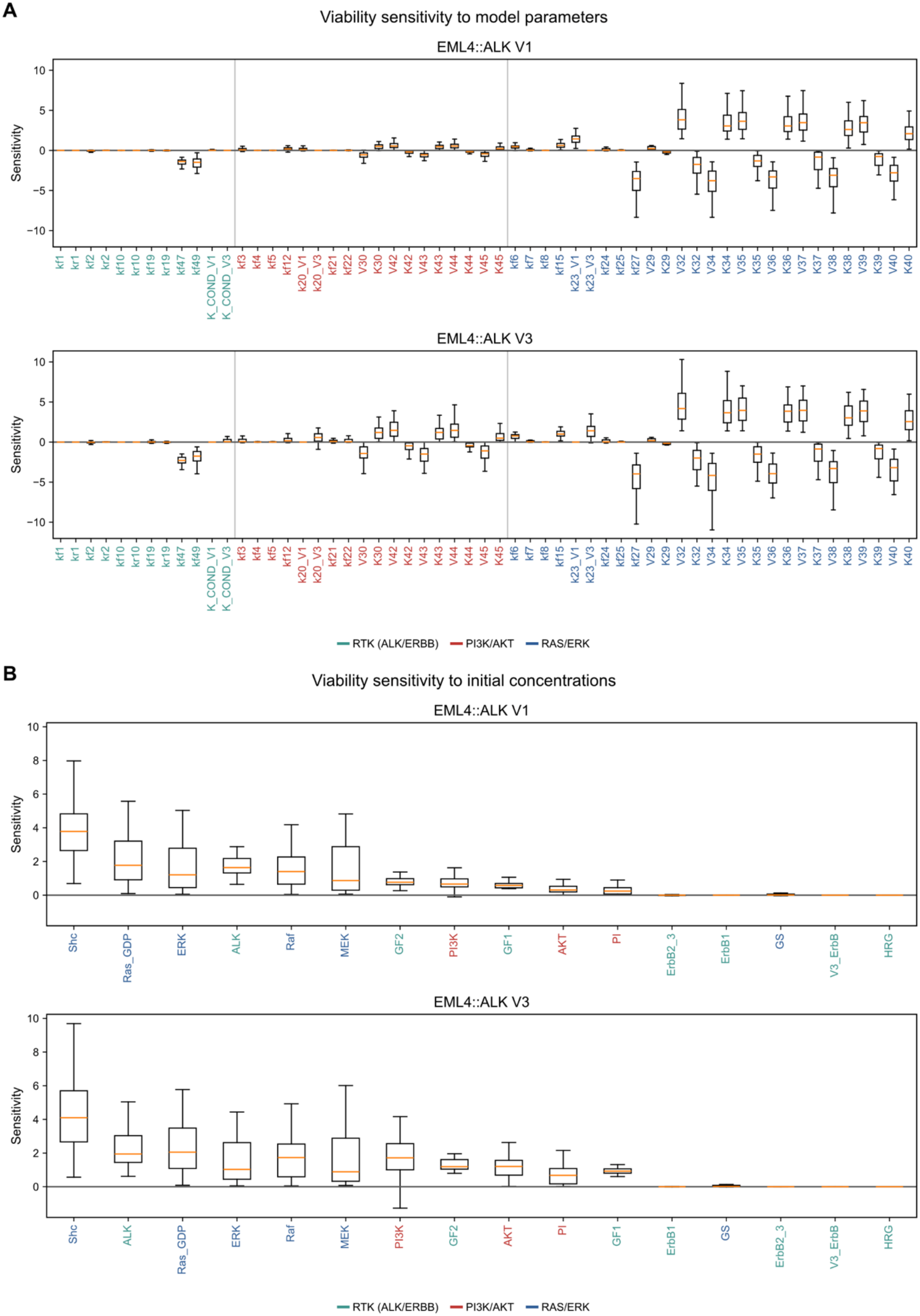
Sensitivity analysis of cell viability. (**A** and **B**) Sensitivity analysis of cell viability, the model output, with respect to model parameters. Sensitivity was calculated as the partial derivative in log-space using a first-order central finite-difference approximation with a perturbation size of 1%. See Methods for the detailed definition. Target label colours indicate the pathway or receptor group of each target: RTK (ALK/ERBB), PI3K/AKT, or RAS/ERK. (**A**) Sensitivities to kinetic parameters in the model. (**B**) Sensitivities to parameters representing initial protein concentrations.

### ALK inhibition redistributes adaptors to ErbB more strongly in V3

To further examine how inhibition affected signalling within the model, we analysed changes in selected reaction fluxes for ALK inhibition alone and for top-ranked combinations. Under ALK inhibition alone, at all inhibition strengths, fluxes associated with ALK binding to PI3K and Shc decreased whereas those associated with ErbB binding to PI3K and Shc increased, directly reflecting the adaptor redistribution assumed in the model. The relative increase in ErbB-PI3K binding flux was greater in V3 than in V1, whereas other reaction fluxes showed no clear variant-specific differences (S6-S8 Figs).

For combinations in which each target was inhibited by 50%, those acting on two proteins within the RAS/ERK pathway, such as pShc_GS + Ras_GTP and pShc_GS + aRaf, reduced the ERK phosphorylation flux by approximately 75% (S6 Fig). At 80% inhibition per target, the combinations targeting one RAS/ERK protein and one PI3K/AKT protein generally reduced ERK phosphorylation flux by approximately 80-90% (S7 Fig). At 10% inhibition per target, combinations targeting two RAS/ERK pathway components upstream of ERK reduced the ERK phosphorylation flux by approximately 20% (S8 Fig). In this model, pERK inhibition affects predicted cell viability but does not itself change the rate of ERK phosphorylation (see Methods). Inhibition strengths also affected the variability of these flux changes across parameter sets, and did so differently for the two pathways (S6-S8 Figs). Changes in ERK phosphorylation flux became more similar across parameter sets at higher inhibition strength, whereas changes in AKT phosphorylation flux became more similar at lower inhibition strength.

**S6 Fig.**
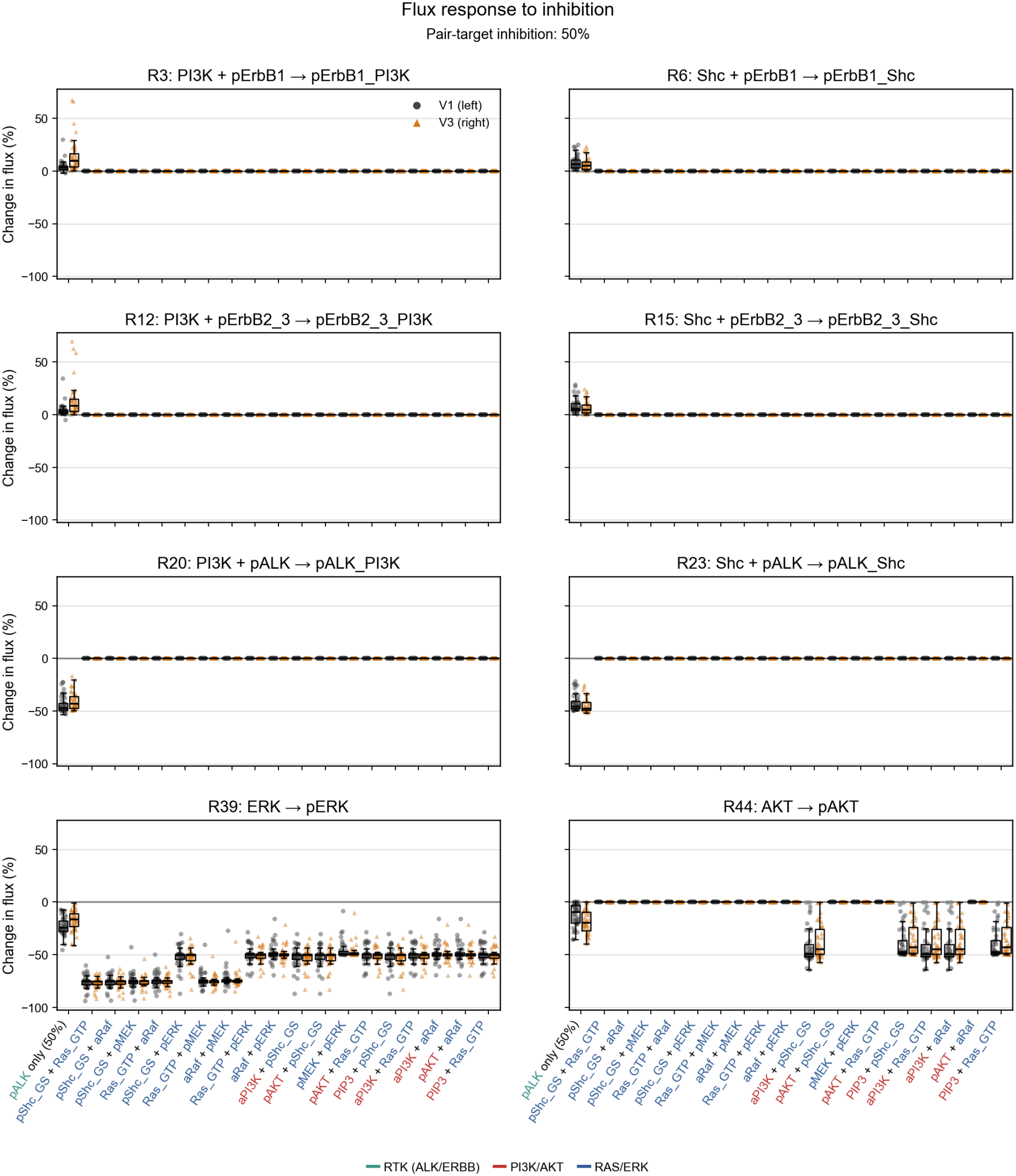
Changes in reaction fluxes upon 50% inhibition per target. Reaction flux changes under the top-ranked inhibition conditions based on the average ranking. Each target in a pair was inhibited by 50%. Each panel corresponds to an individual reaction, and the y-axis shows the relative change in reaction flux. Dark grey circles and orange triangles indicate V1 and V3, respectively. Target label colours indicate the pathway or receptor group of each target: RTK (ALK/ERBB), PI3K/AKT, or RAS/ERK.

**S7 Fig.**
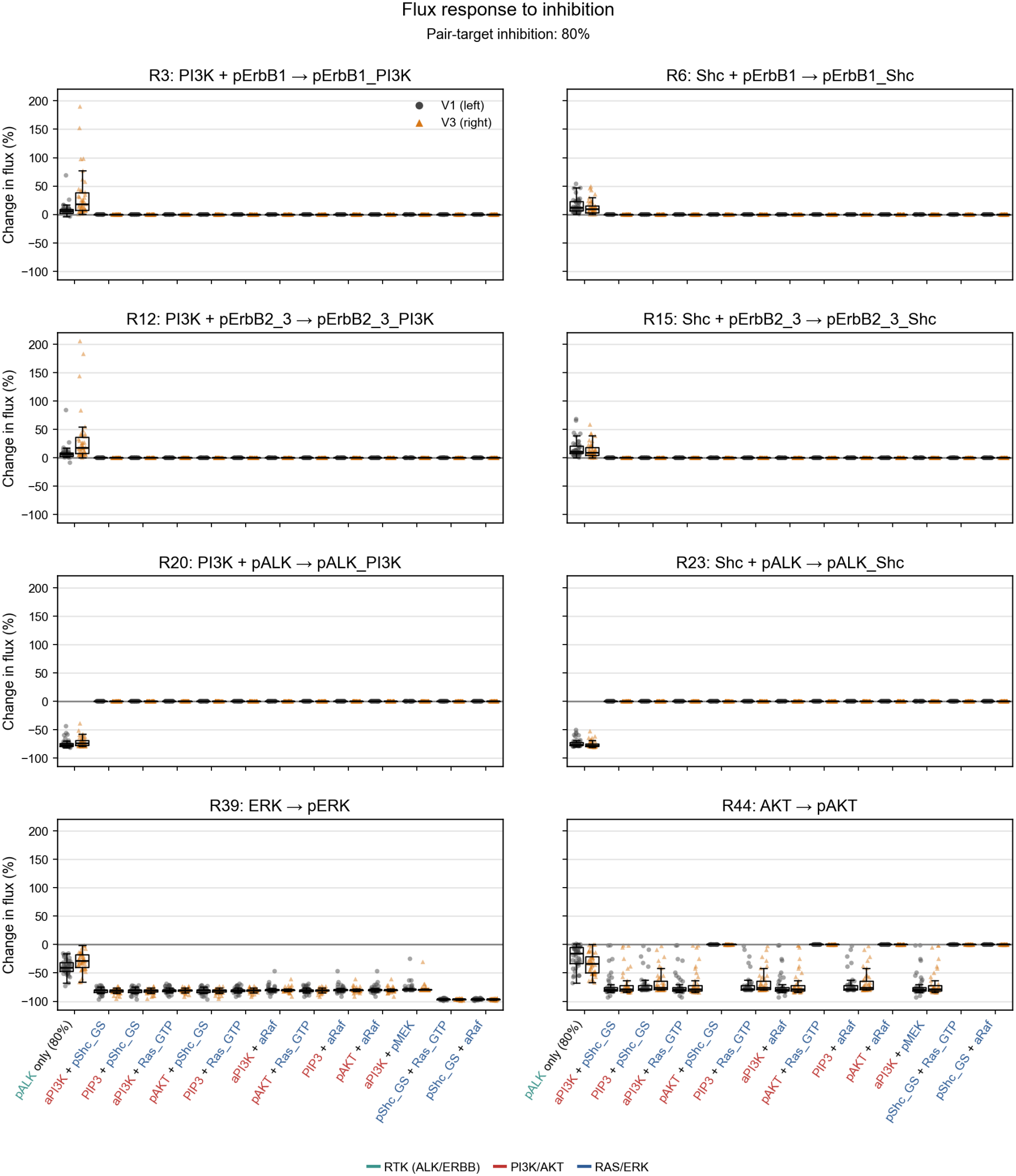
Changes in reaction fluxes upon 80% inhibition per target. Reaction flux changes under the top-ranked inhibition conditions based on the average ranking. Each target in a pair was inhibited by 80%. Each panel corresponds to an individual reaction, and the y-axis shows the relative change in reaction flux. Dark grey circles and orange triangles indicate V1 and V3, respectively. Target label colours indicate the pathway or receptor group of each target: RTK (ALK/ERBB), PI3K/AKT, or RAS/ERK.

**S8 Fig.**
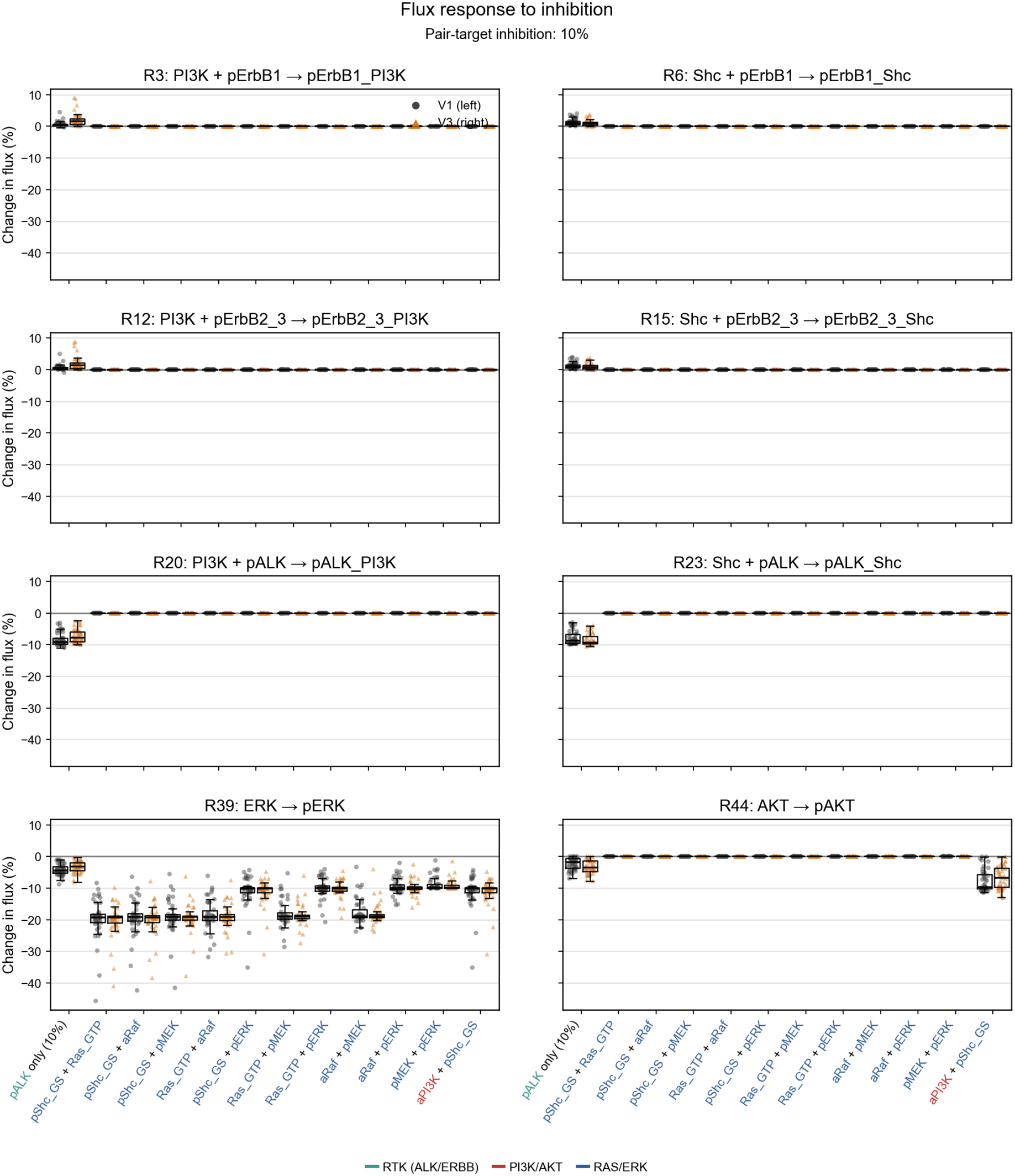
Changes in reaction fluxes upon 10% inhibition per target. Reaction flux changes under the top-ranked inhibition conditions based on the average ranking. Each target in a pair was inhibited by 10%. Each panel corresponds to an individual reaction, and the y-axis shows the relative change in reaction flux. Dark grey circles and orange triangles indicate V1 and V3, respectively. Target label colours indicate the pathway or receptor group of each target: RTK (ALK/ERBB), PI3K/AKT, or RAS/ERK.

### Effect of condensate adaptor sequestration on drug combinations

To examine our assumption of adaptor sequestration and suppression of ErbB by EML4::ALK condensates, we constructed an additional model in which the Hill-type inhibition of ErbB binding to Shc and PI3K was removed, and re-estimated the parameters using the same cell-viability data. The two models fitted the data comparably well, with the objective-function threshold reached in 42 of 50 runs with the condensate-mediated terms and 43 of 50 without them (S1 and S9 Figs). Fitting performance alone therefore did not favour either model structure.

The main qualitative predictions were also preserved. At 50% inhibition of each target, both models showed the same variant-specific trends, with RAS/ERK combinations ranking relatively higher in V1 and PI3K/AKT combinations relatively higher in V3, and combinations involving the Shc-GS complex ranking highly in both variants (Fig 5B and 5C, S10B and S10C Fig). However, combinations targeting proteins within the RAS/ERK pathway tended to rank higher in the model containing the condensate-mediated inhibitory terms than in the model without these terms (Fig 5A and S10A Fig). Thus, the main qualitative predictions were retained after removal of the additional inhibitory terms and re-estimation of the model parameters, although the rankings of individual target combinations differed between the two models. Both models share a structure in which ALK and ErbB compete for the same pools of free Shc and PI3K, and this competition may contribute to the common predictions.

Taken together, we generated a mathematical signalling model using ODEs to describe the signalling from constitutively active EML4::ALK and ErbB-membrane bound receptors. Our study identified relatively greater dependence on RAS/ERK signalling in V1 and on PI3K/AKT signalling in V3, and the Shc-GS complex as a promising combination target in both variants. These conclusions held across multiple independently estimated parameter sets, although the estimated parameter values differed substantially among them and inhibition rankings varied across parameter sets and with inhibition strength.

**S9 Fig.**
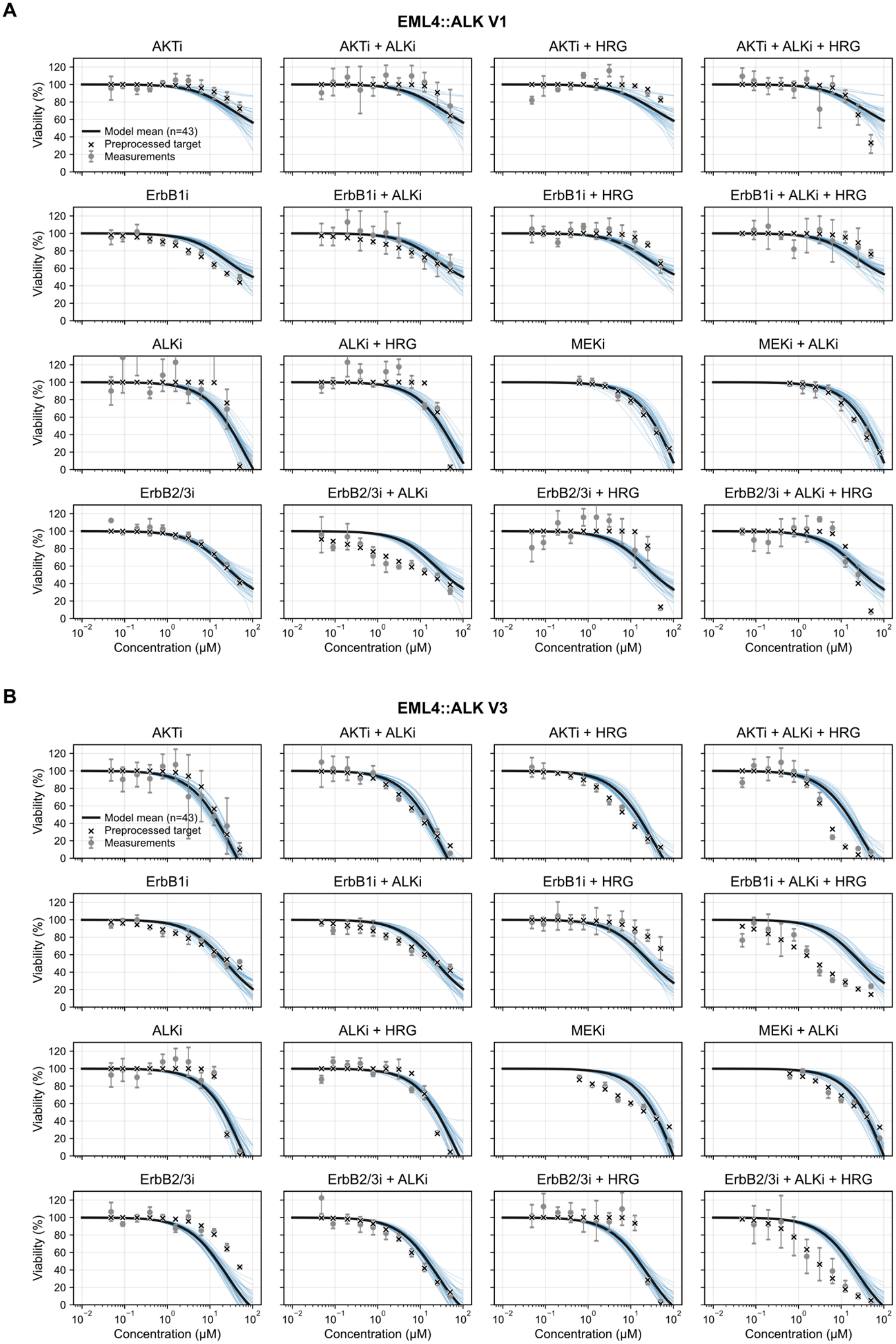
Fitting of drug response curves using the model without condensate-mediated inhibitory terms. (**A** and **B**) Fitting results for all drug-response curves used for parameter estimation using the alternative model in which the Hill-type inhibitory terms regulating the binding of ErbB to Shc and PI3K were removed. Gray dots represent the experimental data, while black crosses indicate the preprocessed data, i.e., the points on the logistic curves fitted to the experimental data that were used as training targets. Blue lines represent the simulation results; light lines correspond to individual parameter sets, and the black line represents their mean. The vertical axis indicates cell viability, and the horizontal axis indicates inhibitor concentration.

**S10 Fig.**
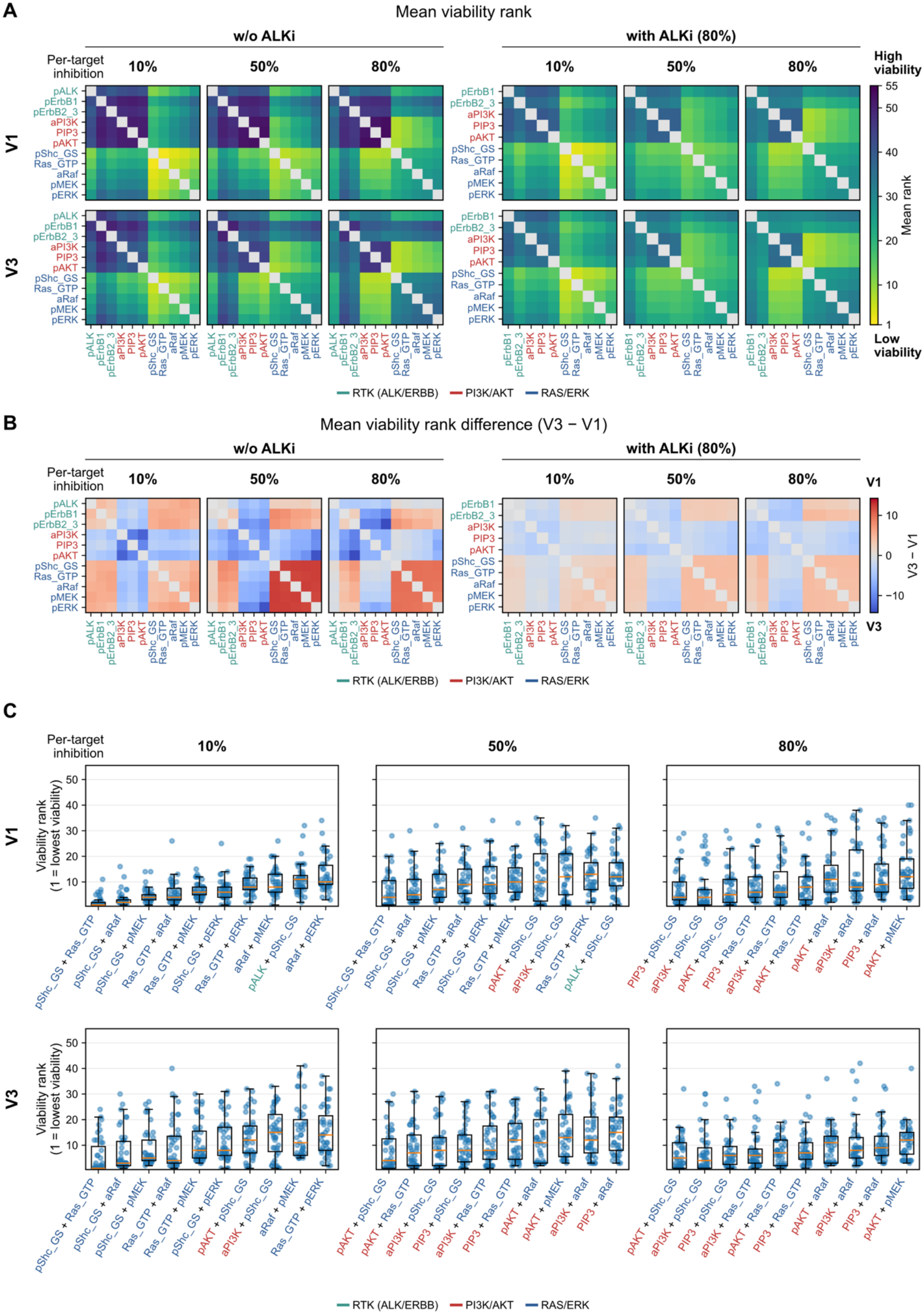
Drug response prediction using the model without condensate-mediated inhibitory terms. The same analysis as in Fig 5 was performed using the alternative model in which the Hill-type inhibitory terms regulating the binding of ErbB to Shc and PI3K were removed. Simultaneous inhibition of two signalling targets was simulated at 10%, 50%, and 80% inhibition per target. In conditions with background ALK inhibition, ALK was inhibited by 80%, while the two targets in each pair were both inhibited by 10 %, 50%, or 80%. In panels A and B, the left three columns show 10%, 50%, and 80% inhibition per target without background ALK inhibition. The right three columns show the same inhibition levels with background ALK inhibition. (**A**) Heatmaps showing drug response prediction results. Each row and column represents an inhibited protein, and each cell shows the predicted outcome when those two proteins are simultaneously inhibited. Colors indicate, averaged across all parameter sets, mean cell viability rank from low (yellow = 1) to high (blue = 55). Target label colours indicate the pathway or receptor group of each target: RTK (ALK/ERBB), PI3K/AKT, or RAS/ERK. (**B**) Heatmap showing, for each parameter set, the rank calculated for both V1 and V3, with the mean of (V3 rank minus V1 rank) plotted. Red indicates higher sensitivity in V1 for that combination, while blue indicates higher sensitivity in V3. (**C**) Plots showing, with rank on the vertical axis, each parameter set represented as a single dot for each inhibitor combination, displaying the 10 combinations with the lowest mean rank for each variant and inhibition level without background ALK inhibition.

## Discussion

Although ALK-targeted therapy has transformed the treatment of ALK-positive NSCLC, a subset of patients do not have a durable response, while initially good responders develop resistance, frequently through ALK-independent bypass signalling (3, 23, 24). Here we developed a mathematical model describing signalling differences between EML4::ALK variants and their drug resistance through ErbB signalling, and used it to identify candidate target combinations and predict variant-specific drug sensitivities in ErbB-driven bypass mechanisms.

In our model, EML4::ALK V1 showed a stronger response to inhibition of the RAS/ERK pathway, whereas V3 showed a relatively stronger response to inhibition of the PI3K/AKT pathway. These variant-specific trends are broadly consistent with previous experimental studies reporting substantial responses to MEK inhibition in V1 and greater dependence on AKT signalling in V3 (1, 12, 14), indicating that the model reproduced previously reported differences in downstream signalling dependencies between the two variants (1, 14).

Previous studies have reported that acute ALK inhibition or acquired ALK resistance increases ErbB2/ErbB3 activities and other tyrosine kinases in the cells harbouring EML4::ALK V3, but not in V1 (12, 14). This asymmetry is consistent with our model, in which V3 showed a stronger predicted PI3K/AKT dependence (Fig 5B), and in which the relative increase in ErbB-PI3K binding flux upon ALK inhibition was greater in V3 than in V1 (S6-S8 Figs). Clinically, ErbB3 and EGFR/ErbB1 overexpression has been observed in primary and secondary tumours of ALK-positive NSCLC patients and is associated with poor prognosis (25, 26). Our model builds on these observations and on existing quantitative models of ErbB signalling (27–29), representing the additive contribution of ErbB signalling upon loss of ALK activity.

While our modelling work focused on crosstalk between EML4::ALK and ErbB family, we also included an inhibitory effect of EML4::ALK condensates on ErbB signalling through sequestration of adaptors such as Shc and PI3K. We and others have reported that biomolecular condensates orchestrate EML4::ALK oncogenic signalling and are differentially modulated by ALK inhibitors (6, 7, 30), recruiting several adaptors including PTPN11 (SHP2) and Shc to drive downstream activation (7, 14). Gonzalez-Martinez et al. further showed that loss of EML4::ALK V1 condensates releases adaptors such as GRB2 and resensitises RTK signalling via membrane-bound ErbB receptors (21). The same group subsequently reported that lower-order cytoplasmic assemblies of RTKs, primarily in a diffuse phase, can also drive oncogenic signalling in the absence of condensation (31).

A notable outcome of our analysis is that the main qualitative predictions did not depend on condensate-mediated adaptor sequestration. Removing this mechanism from the model and re-estimating the parameters preserved the variant-specific pathway dependencies and the high ranking of Shc-containing combinations, and altered only the relative rankings of individual pairs. Both formulations share a structure in which ALK and ErbB compete for the same pools of free Shc and PI3K, and this competition appears sufficient to generate the variant-specific behaviour we observed. Condensate-mediated sequestration would then modulate the strength of this competition rather than create it. This is consistent with the report that lower-order cytoplasmic assemblies of RTKs can drive oncogenic signalling in the absence of condensation (31), and suggests that the adaptor competition itself, rather than the physical state in which it occurs, is the more immediate determinant of how signalling redistributes under ALK inhibition.

Collectively, these observations suggest that condensation contributes to, rather than being required for, EML4::ALK oncogenic signalling. We therefore represented condensate-mediated sequestration as an additional layer of regulation, in which the combined sequestration of Shc and PI3K by EML4::ALK condensates suppresses interactions of activated ErbB receptors with both adaptors. Consistent with this additive role, removing these terms from the model did not alter the main qualitative predictions. However, the effects of the condensates on pathway choice in ALK-driven and bypass signalling remain to be explored experimentally. This will be important to establish a dataset to enable mathematical modelling of this phenomenon.

A notable finding from our model was the frequent appearance of Shc in high-ranking combinations, paired with targets such as PI3K, AKT, Raf and RAS. Shc couples activated RTKs to GRB2-SOS complexes to drive RAS/ERK signalling (32, 33), and in our model it is shared between ALK and ErbB, receiving input from both receptors and transmitting it to the RAS/ERK cascade. In the model, Shc and PI3K occupy symmetrical positions as the entry points of the RAS/ERK and PI3K/AKT cascades, each competed for by ALK and ErbB. The variant-specific differences we observed follow from the relative strengths of these two competitions.

Among combinations involving a receptor tyrosine kinase-related target, ALK plus Shc showed the best mean rank in both variants, although these ranked lower than several combinations of Shc with downstream signalling proteins. However, the ranking used in our analysis reflects only the predicted reduction in cell viability and does not account for therapeutic selectivity. Given the limited expression of ALK in most normal tissues, combined inhibition of ALK and Shc may therefore have additional therapeutic value not captured by the present model.

While our model captured signalling rewiring and predicted differential responses to inhibition between the EML4::ALK variants, several limitations should be considered. First, the model parameters could not be uniquely identified from the available data. Parameter sets with comparable fits produced substantially different signalling dynamics and inhibition-ranking patterns. We therefore retained an ensemble rather than a single fit. Time-course measurements of ERK and AKT phosphorylation would constrain the model considerably better than viability data alone.

Second, several components of the model are simplified. The greater contribution of ErbB3-related signalling in V3 was represented phenomenologically by an increased initial ErbB2/3 concentration. This aggregates several possible mechanisms, including differences in ErbB2/3 activation, adaptor binding and downstream signal transmission, which the viability data cannot distinguish. Cell viability was represented as a linear combination of time-integrated ERK and AKT activities (34, 35), which may limit the fit under some conditions; a nonlinear formulation such as a Hill-type function might offer greater flexibility. Similarly, condensate-mediated adaptor sequestration was included as a simplified representation of a reported mechanism, and the present viability data could not discriminate this formulation from one without it. Future experimental validation will be required to evaluate the predicted vulnerabilities and further refine the model.

Despite these limitations, the model points to adaptor-level intervention as a strategy worth pursuing. Shc ranked highly in both variants because it is shared between ALK and ErbB in our model, so that suppressing it affects signalling from both receptors at once, which inhibition of either receptor alone cannot achieve. Shc itself is not currently a druggable target, and this result may therefore be better interpreted as indicating that adaptor-level signal convergence represents a potential vulnerability, rather than that Shc should be targeted directly. In this regard, SHP2, for which allosteric inhibitors are currently in clinical development (8), occupies a similar position in receptor-proximal adaptor signalling and may provide one approach to examining this prediction experimentally. More broadly, our results suggest that the two most common EML4::ALK variants may require different combination strategies, and provide testable predictions for which combinations to prioritise in each.

## Material & Methods

### Model development and numerical simulation

In this study, EML4::ALK signal transduction was represented using ODEs. A model was further constructed to predict cellular activity upon drug administration from this output. The ERK pathway and the AKT pathway were selected as the pathways relevant to cellular activity and were modelled accordingly.

The temporal dynamics of the intracellular signalling network were described using ordinary differential equations based on mass-action kinetics and Michaelis-Menten kinetics. The model was constructed using the Text2Model functionality of BioMASS (version 0.14.0), which converts textual descriptions of reaction equations into executable ODE functions in Python (36, 37). The model text used in this study is provided in S1 Model Text. Numerical integration was performed using the backward differentiation formula (BDF) method (38). For parameter estimation, drug-response prediction, and the analyses shown in Figures 4B and 7, the relative and absolute tolerances were set to to rtol = atol = 10^−4^. Tighter tolerances (rtol = atol = 10^−6^) were used for time-course and reaction-flux analyses, calculations of time-integrated reaction activities and protein levels, and sensitivity analysis.

### Representation of the condensate

The effect of the condensate on signalling was represented by the following equation.

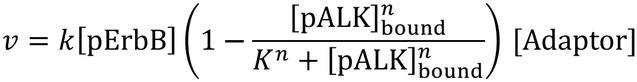

Here, *v* is the binding rate of the adaptor and ErbB, *k*, *K*, and *n* are parameters, [pErbB] is the concentration of pErbB, [Adaptor] is the concentration of adaptor (Shc or PI3K) not bound to ALK or ErbB, and [pALK]_bound_ is the concentration of pALK bound to the adaptor. The Hill coefficient n was fixed at 2 for both variants. Only adaptor-bound pALK was included in this term because previous studies have suggested that adaptor interactions contribute to condensate formation (7).

### Formulation of inhibitory effects

The effect of an inhibitor was represented by the following equation.

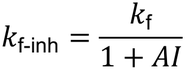

Here, *k*_f_ is the binding rate constant prior to inhibition, *A* is the inhibition constant, *I* is the inhibitor concentration, and *k*_f-inh_ is the binding rate constant after inhibition. In the experimental data used for training, five inhibitors—erlotinib (ERL), sapitinib (SAP), lorlatinib (LOR), U0126 (MEK inhibitor), and AKT VIII (AKT inhibitor)—were used. The correspondence between each of these inhibitors and the model parameter or signal modified to represent its inhibitory effect is summarized in S1 Table. Note that the ErbB family consists of four proteins, which further form homo- and hetero-dimers. In this study, these are simplified into two variables—ErbB1, inhibited by ERL, and ErbB2_3, inhibited by SAP. In addition to the inhibitor conditions, there are also conditions in which HRG was added; rather than using the experimentally set concentration directly, the amount of HRG added was also learned as a parameter, considering the volume ratio between the inside and outside of the cell. One point to consider here is that, in a plot with drug concentration on the x-axis and cell viability on the y-axis, the inhibition equation used in this model includes *A* as a scaling factor for the inhibitor concentration *I*. This means that the horizontal (concentration) axis can effectively be rescaled freely during fitting. Therefore, the information effectively used for training in this study is the “shape of the drug response curve.”

### Representation of differences between variants

To represent the differences between the two variants, the following assumptions were incorporated into the model:

1. The concentration of ErbB2_3 is higher in V3.
2. The value of *K* in the condensate equation differs between the variants.
3. The adaptor-binding rate of ALK differs between the variants.

For assumption 1, the difference in the initial ErbB2_3 concentration between V1 and V3 was represented by a single parameter and included in parameter estimation. This assumption was motivated by the difference in response to LOR between H3122 cells harbouring the EML4::ALK V1 variant and H2228 cells harbouring the V3 variant. A previous study showed that combining LOR with either an ErbB3 inhibitor or an AKT inhibitor produced a particularly pronounced reduction in cell viability in V3 cells (14). Because ErbB3 generally strongly activates the PI3K-AKT pathway (39), we adopted the biological interpretation that V3 cells are more dependent than V1 cells on ErbB3-mediated signalling. Assumption 1 was therefore introduced as a phenomenological representation of this difference.

It should be noted that the AKT-pathway dependence of ErbB3 signalling was not explicitly incorporated into the model. The variant-specific assumptions were differences in the initial ErbB2_3 concentration, the value of *K* in the condensate equation, and the adaptor-binding rate of ALK; no assumption regarding dependence on a specific downstream pathway was included. Therefore, the relative dependence on the ERK and AKT pathways predicted by the model arises from parameters estimated by fitting the drug-response data under these structural assumptions, rather than from pathway dependence being imposed on the model a priori.

### Prediction of cellular activity

The formulation for predicting cell viability was developed with reference to previous modelling approaches that estimate relative cell viability from signalling outputs (34) and relate time-integrated signalling features to cell proliferation (35). Cell viability was predicted from the solution of the ODEs using the following equation.

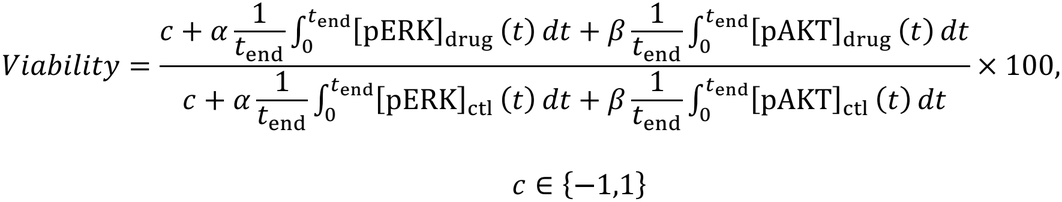

Here, *α* and *β* are parameters; [pERK]_drug_ and [pAKT]_drug_ denote the concentrations of ERK and AKT, respectively, under drug administration, while [pERK]_ctl_ and [pAKT]_ctl_ denote their concentrations under control conditions. These concentrations are assumed to be functions of time, and *t*_end_ denotes the end time of the ODE simulation. The parameters *α* and *β* were also subject to parameter estimation, but were estimated using a different method from that used for the other parameters. Details are described in the Parameter estimation section. The model was designed to capture the early signalling response following drug treatment rather than the full time course of cell proliferation. We assumed that the integrated ERK and AKT activities during this early response provide a proxy for the subsequent cell-viability outcome. Signalling was therefore simulated for 1,800 seconds.

### Training datasets

Experimental data from cell viability assay were obtained from a previous study (14). Drug-dose response assay (CellTiterGlo) measured the number of metabolically active living cells by measuring ATP. Datasets from ALK inhibition (LOR), ErbB inhibition (ERL and SAP), AKT inhibition (AKT VIII) and MEK inhibition (U0126) were used to assess the cell viability in endogenously EML4::ALK expressed H3122 (EML4::ALK V1) and H2228 (EML4::ALK V3) cell lines. The complete training dataset, including the specific drug combinations and concentrations used for model fitting, is available in the accompanying GitHub repository.

Some of the experimentally measured data included survival rates exceeding 100%, which can be explained by measurement noise or by paradoxical activation. Since neither of these effects is the focus of this study, preprocessing was performed to suppress their influence. Specifically, the drug response curves were first fitted with a logistic function by minimizing MAE using the SLSQP algorithm (40) implemented in *scipy.optimize.minimize* (41). The maximum value of the fitted logistic function was then normalized to 100, and the fitted logistic function values at each measured concentration were used as the training targets. This allowed the analysis to proceed without needing to account for noise or paradoxical activation.

### Parameter estimation

Parameter estimation was performed using differential evolution with RMSE as the objective function (22). The implementation used the *scipy.optimize.differential_evolution* function (22, 41). The hyperparameters used for differential evolution are shown in S2 Table.

To account for identifiability issues and avoid relying on a single optimal solution, 50 independent parameter-estimation runs were performed using different random seeds. The termination criterion was defined based on the goodness of fit rather than parameter convergence. To reduce the computational cost associated with evaluating the stopping criterion, the RMSE threshold was assessed every 10 generations. An estimation run was terminated when the RMSE was below 14 at one of these evaluations. If an RMSE below 14 was not achieved within 300 generations, the resulting parameter set was excluded from subsequent analyses. The threshold of 14 was empirically chosen as a practical criterion that could be reached within a feasible computational time while excluding parameter sets with poor fits. The model without condensate-mediated inhibition was fitted independently using the same parameter-estimation procedure and acceptance criterion.

The approximate parameter scales were chosen so that the model could generate ERK and AKT signalling dynamics with timescales and response patterns comparable to previously reported growth-factor-induced signalling dynamics in serum-starved cancer cells (42). Because these data were obtained in different cell lines and were not used as direct training data in the present study, they were used only as a qualitative guide for determining the approximate order of magnitude of the parameters. For saturation-related parameters such as *K* values, the ranges were chosen to include values over which changes in the parameter could affect the simulated signalling dynamics. Broad search ranges were then defined heuristically around these approximate scales, and each parameter was constrained to the range shown in S3 Table and estimated in log space.

### Nested structure for cellular activity parameters

The parameters related to cellular activity directly determine the output and are therefore highly influential; this is thought to cause the objective function to take on a curved, valley-like shape. In addition, since no prior knowledge is available, it is difficult to set the range of initial seeds for differential evolution for these parameters. For this reason, the cellular activity parameters were estimated separately from the ODE parameters, such as the rate constants. Specifically, the following steps were used:

1. Generate initial values for differential evolution and solve the ODEs.
2. Use the L-BFGS-B algorithm (43) to find the cellular activity parameters that minimize the objective function.
3. Return the objective function value minimized in step 2 to the differential evolution algorithm.

By carrying out this nested optimization, both the ODE parameters and the cellular activity parameters were estimated. In addition, based on the assumption that both AKT and ERK have a positive effect on cell viability, we constrained the sign of the parameters *α* and *β* to be positive. Specifically, optimization was performed separately with the constant (c) fixed at +1 and −1, while both *α* and *β* were constrained to be nonnegative. The solution with the lower objective-function value was then selected. The root mean squared error between the predicted and experimental cell viability values was used as the objective function, and *α* and *β* were optimized using the L-BFGS-B algorithm under non-negativity constraints.

### Time-integrated reaction activities and protein levels

Fig 3 and Fig 4A report the time-integrated reaction activities and protein levels, respectively. Both quantities were calculated for each accepted parameter set and EML4-ALK variant over a simulation period of t_end_ = 1800 s (30 min), using the definitions below. Simulations used the backward differentiation formula method, with relative and absolute tolerances of 10^−6^, and were performed without additional heregulin stimulation.

For reaction r, parameter set k, variant v, and condition c, the time-integrated reaction activity was defined as

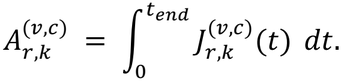

For the unidirectional reactions analysed here, J is the instantaneous reaction rate evaluated from the simulated concentrations and the corresponding model parameters.

Integrals were calculated using the trapezoidal rule on trajectories sampled at 1 s intervals. With reaction rates expressed in μM s^−1^, integrated reaction activities have units of μM.

Reaction activities were calculated under untreated conditions and following 80% virtual ALK inhibition. The latter was implemented by multiplying the variant-specific rate constants for pALK association with PI3K and Shc, corresponding to reactions R20 and R23, by 0.2 before simulation. Variant differences were calculated within each parameter set as

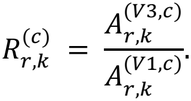

The representative ratio for each reaction and condition was the median of these paired ratios across accepted parameter sets,

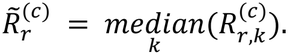

Thus, variant comparisons retained the pairing between V1 and V3 simulations generated from the same fitted parameter set. Ratios were calculated from positive activities without adding pseudocounts.

Time-integrated protein levels were calculated under untreated conditions. For protein or protein pool p, the integrated concentration was defined as

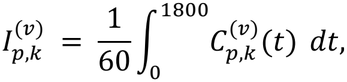

where time is expressed in seconds and C is the simulated concentration of the selected species or the sum of concentrations comprising the pool. The factor 1/60 converts the result to μM·min. Integrals were calculated using the trapezoidal rule on trajectories sampled at 0.1 s intervals.

The analysed species and pools were free pALK, PI3K-bound pALK, Shc-bound pALK, total phosphorylated ALK, pAKT, and pERK. The pooled concentrations were defined as

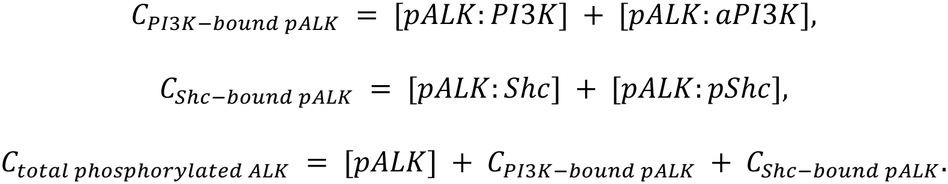

Square brackets denote model species concentrations, and a colon denotes a molecular complex. For each species or pool, V1 and V3 integrals were compared within the same fitted parameter set. These integrals quantify accumulated protein levels over the simulation window, rather than endpoint concentrations.

### Variant-specific parameter substitution

To examine how variant-specific settings affected the balance of downstream signalling, we individually replaced the V3 ALK-PI3K binding rate constant (k20) or the ALK-Shc binding rate constant (k23) with the corresponding V1 value within each accepted parameter set. We also evaluated a condition in which all four variant-specific settings, including the two binding rate constants, *K* in the condensate equation, and the initial ErbB2/3 concentration were all set to their V1 values. This condition is equivalent to the V1 simulation using the same parameter set.

The signalling balance under each condition was evaluated as the ratio of the time-averaged pAKT and pERK signals weighted by their respective coefficients in the viability model:

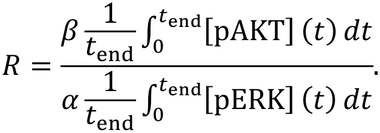

Here, *α* and *β* are the coefficients for pERK and pAKT, respectively, in the viability model. All other fitted values, including the viability coefficients, were held fixed.

### Sensitivity analysis

The local sensitivity of cell viability to each ODE parameter and initial concentration estimated during model fitting was evaluated using a central finite difference approximation in log space. For a parameter *p* at its baseline value, simulations were performed with the parameter set to 1.01*p* and *p*/1.01, respectively, and the sensitivity *S* was defined as follows.

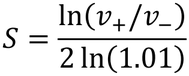

Here, *v*_+_ and *v*_−_ denote the cell viability values calculated when the corresponding initial concentration or model parameter was set to 1.01 times and 1/1.01 times its baseline value, respectively. Each initial concentration and model parameter was perturbed individually, and the local sensitivity of cell viability was calculated using the equation above. This definition corresponds to a central finite difference approximation of the logarithmic sensitivity, that is, the derivative of the logarithm of cell viability with respect to the logarithm of the parameter. A positive sensitivity indicates that cell viability increases as the parameter increases, whereas a negative sensitivity indicates that cell viability decreases as the parameter increases.

### Drug target prediction

Drug response was predicted by simulating cell viability following the simultaneous inhibition of two signalling targets. In this analysis, an inhibition scheme independent of any specific drug was used instead of the drug-specific inhibition equations used for parameter estimation. Inhibition of each target was implemented by reducing the corresponding reaction-rate parameters by the specified fraction. For pAKT and pERK inhibition, the pAKT and pERK signals obtained after solving the ODEs were instead reduced according to the specified inhibition fraction before calculation of cell viability. The correspondence between each inhibition target and the reaction-rate parameters modified in the model is provided in S4 Table.

Target-pair inhibition was evaluated at inhibition levels of 10%, 50%, and 80% per target. Simulations were performed with or without 80% background ALK inhibition. Under 80% background ALK inhibition, the two additional targets were selected from the targets other than ALK.

To compare the relative inhibitory effects of target combinations, all target pairs were ranked according to their predicted cell viability within each parameter set. The target pair with the lowest predicted cell viability was assigned rank 1, and the remaining pairs were ranked in ascending order of predicted cell viability. This procedure reduces differences in scale among parameter sets and facilitates comparison of the relative strengths of inhibition effects, which are the principal quantities of interest in the prediction.

### Comparison of reaction flux changes following target inhibition

To examine how target inhibition affected signalling, we compared changes in reaction fluxes following inhibition of highly ranked target pairs or ALK alone. At each inhibition level (10%, 50%, or 80% per target), the top 10 target pairs were selected separately for V1 and V3 based on their mean ranks across accepted parameter sets. The selected pairs were pooled across variants, with duplicates removed, and all pairs were evaluated in both variants. ALK inhibition alone was also evaluated at the same inhibition level.

The reactions analysed were the binding of PI3K or Shc to activated ErbB1, ErbB2/3, or ALK and the phosphorylation of ERK and AKT (R3, R6, R12, R15, R20, R23, R39, and R44).

For each accepted parameter set and variant, the time-averaged flux of reaction *r* under condition *q* was defined as:

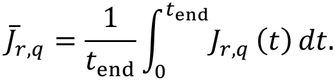

Here, *J_r_*_,*q*_(*t*) denotes the instantaneous reaction rate obtained from the simulation under condition *q*. The percentage change in flux following inhibition was calculated relative to the uninhibited condition for the same parameter set and variant:

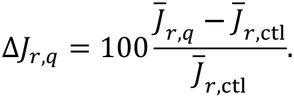

Here, the subscript “ctl” denotes the uninhibited condition. Positive and negative values indicate increases and decreases in flux, respectively. Individual values from the accepted parameter sets were plotted as points, with their distributions shown as boxplots.

### Comparison of within- and cross-pathway combinations

To examine how the relative advantage of within- and cross-pathway combinations varied with inhibition strength, we compared combinations of two RAS/ERK pathway targets with combinations of one RAS/ERK pathway target and one PI3K/AKT pathway target. For brevity, these are hereafter referred to as EE (ERK-ERK) and EA (ERK-AKT) pairs, respectively. The RAS/ERK targets included Shc-GS, Ras-GTP, aRaf, pMEK, and pERK, whereas the PI3K/AKT targets included aPI3K, PIP3, and pAKT. This yielded 10 EE pairs and 15 EA pairs.

The same inhibition level was applied to both targets in each pair and varied from 5% to 95% in increments of 5 percentage points. For each parameter set and variant, we identified the lowest predicted viability among EE pairs and among EA pairs at each inhibition level, and subtracted the EE minimum from the EA minimum:

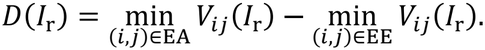

Here, *I*_r_ denotes the inhibition fraction for each target, expressed on a scale from 0 to 1, and *V*_ij_(*I*_r_) denotes the predicted cell viability following simultaneous inhibition of targets i and j. *D*(*I*_r_) is expressed in percentage points, with positive values indicating that the best EE pair gives lower predicted viability than the best EA pair. We also calculated the percentage of parameter sets for which *D*(*I*_r_) > 0 at each inhibition level.

### Comparison of single-target and additional inhibitory effects between pathways

To evaluate single-target effects and the additional effects of a second target, we defined a weighted signal (*W_q_*) from the time-averaged pERK and pAKT signals using their respective coefficients in the viability model:

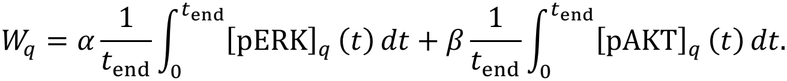

Here, *q* denotes the inhibition condition. The inhibitory effect under each condition, *E_q_*, was calculated as the percentage reduction relative to the untreated signal *W*_ctl_:

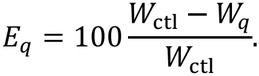

At 10%, 50%, and 80% inhibition per target, we determined the largest single-target effect within each of the RAS/ERK and PI3K/AKT pathways for each parameter set, variant, and inhibition level. We then held the RAS/ERK target with the largest single-target effect, *i*\*, fixed and selected a second target from either the same RAS/ERK pathway or the PI3K/AKT pathway. The additional effect of a second target *j* was defined as the difference between the effect of combined inhibition and that of inhibiting the first target alone:

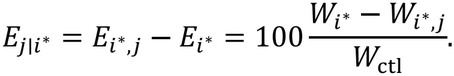

For each pathway, we selected the second target that maximized this additional effect. The first and second targets were required to be distinct. For each metric, we plotted the median across accepted parameter sets and showed the range between the 25th and 75th percentiles as a shaded band.

## Code and data availability

The model code, analysis scripts, training data, and fitted parameter sets used in this study are publicly available at https://github.com/muramatsu-yu/EML4ALK-model.

Instructions for running the analyses and setting up the computational environment are provided in the repository.

## Use of artificial intelligence tools

Program code was generated using GitHub Copilot and Codex. In addition, ChatGPT (GPT-4.5, GPT-5) was used for literature review. Claude Sonnet 4.6 / 5, GPT-5.6 and GPT-6 were used for editing of the text.

## Acknowledgments

We thank Dr. Hiroaki Imoto, Dr Akira Imamoto, and Mr. Kiwamu Arakane for the initial model construction and helpful discussions. This study was supported in part by JSPS Bilateral Programs (JPJSBP120245703), JST ASPIRE Program (JPMJAP24B1), JST CREST Program (JPMJCR21N3) and JST ARiSE Program (JPMJAR2623) to M.O., and by a Research Grant from the Medical Research Council (MR/X008673/1) and BBSRC (UKRI247) to R.B. This study was supported by research visiting grant to J.S. for International Collaborative Research with Institute for Protein Research (IPR), the University of Osaka.

## Supplementary Information

**S1 Table.** Implementation of inhibitors used for parameter estimation. The table shows the correspondence between each inhibitor used in the training data and the model parameter or signal modified to represent its inhibitory effect. For ERL, SAP, LOR, and MEKi, inhibition was implemented by reducing the corresponding reaction-rate parameters according to the inhibitor concentration and the fitted inhibition constant. For AKTi, the pAKT signal used in the cell-viability calculation was directly scaled instead of modifying a reaction-rate parameter.

| **Inhibitor** | **Parameters modified** | **Model reaction or signal affected** |
|---|---|---|
| ERL (Erlotinib) | kf3, kf6 | Binding of pErbB1 to PI3K (reaction 3) and Shc (reaction 6) |
| SAP (Sapitinib) | kf12, kf15 | Binding of pErbB2_3 to PI3K (reaction 12) and Shc (reaction 15) |
| LOR (Lorlatinib) | k20_V1, k20_V3, k23_V1, k23_V3 | Binding of pALK to PI3K (reaction 20) and Shc (reaction 23) |
| MEKi (U0126) | V39 | ERK phosphorylation by pMEK (reaction 39) |
| AKTi (AKT VIII) | - | Direct scaling of the pAKT signal used in the cell-viability calculation |

**S2 Table.** Parameter estimation settings. Hyperparameters used for parameter estimation. Parameter estimation was performed using differential evolution and independently repeated with multiple random seeds.

| **Hyperparameter** | **Value** |
|---|---|
| maxiter | 300 |
| popsize | 5 |
| seed | 1, 2, …, 50 |
| updating | deferred |
| polish | false |

**S3 Table.** Parameters fixed at zero were excluded from parameter estimation. Parameter ranges used for parameter estimation. The ranges were defined according to parameter type, and parameter estimation was performed within these bounds. For the cell viability parameters α and β, a numerical lower bound of 10^−10^ was imposed, with no upper bound.

| **Parameter category** | **Minimum** | **Maximum** |
|---|---|---|
| Initial concentration of proteins before activation | 1 | 100 |
| Initial concentration of activated proteins | 0 | 0 |
| Initial concentration of growth factors | 0.1 | 10 |
| Rate constants | 0.01 | 1 |
| Equilibrium constants | 0.5 | 50 |
| Amount of added HRG | 0.1 | 10 |
| Difference in ErbB2_3 abundance between V1 and V3 | 1 | 100 |
| Inhibition constants | 0.0008 | 0.08 |
| Parameters included in the cell viability equation (*α* and *β*) | 10<sup>−10</sup> | ∞ |

**S4 Table.** Implementation of target inhibition used for drug-response prediction. The table shows the correspondence between each inhibition target and the model parameter or signal modified to represent its inhibition. In the drug response predictions, inhibition was implemented independently of specific drugs by reducing the corresponding reaction rate parameters by the specified fraction. For pAKT and pERK, the corresponding signals used in the cell viability calculation were directly scaled instead of modifying reaction rate parameters.

| **Inhibition target** | **Parameters modified** | **Model reaction affected** |
|---|---|---|
| pALK | k20_V1, k20_V3, k23_V1, k23_V3 | Binding of pALK to PI3K (reaction 20) and Shc (reaction 23) |
| pErbB1 | kf3, kf6 | Binding of pErbB1 to PI3K (reaction 3) and Shc (reaction 6) |
| pErbB2_3 | kf12, kf15 | Binding of pErbB2_3 to PI3K (reaction 12) and Shc (reaction 15) |
| aPI3K | V42 | PIP3 production by aPI3K (reaction 42) |
| PIP3 | V44 | AKT phosphorylation by PIP3-dependent signalling (reaction 44) |
| pAKT | **-** | Direct scaling of the pAKT signal used in the cell-viability calculation |
| pShc_GS | V32 | Ras activation by pShc_GS (reaction 32) |
| Ras_GTP | V35 | Raf activation by Ras_GTP (reaction 35) |
| aRaf | V37 | MEK phosphorylation by aRaf (reaction 37) |
| pMEK | V39 | ERK phosphorylation by pMEK (reaction 39) |
| pERK | - | Direct scaling of the pERK signal used in the cell-viability calculation |

## Notes

### Competing Interest Statement

The authors have declared no competing interest.

## References

1. Hrustanovic G, Olivas V, Pazarentzos E, Tulpule A, Asthana S, Blakely CM, et al. RAS-MAPK dependence underlies a rational polytherapy strategy in EML4-ALK-positive lung cancer. Nat Med. 2015;21(9):1038–47.

2. Soda M, Choi YL, Enomoto M, Takada S, Yamashita Y, Ishikawa S, et al. Identification of the transforming EML4-ALK fusion gene in non-small-cell lung cancer. Nature. 2007;448(7153):561–6.

3. Elshatlawy M, Sampson J, Clarke K, Bayliss R. EML4-ALK biology and drug resistance in non-small cell lung cancer: a new phase of discoveries. Mol Oncol. 2023;17(6):950–63.

4. Lin JJ. ALKOVE-1: Efficacy and safety of neladalkib in patients with advanced ALK + NSCLC. In: Enriqueta F, Byoung CC, Benjamin B, Geoffrey L, Lorenza L, Luis P-A, et al., editors. Journal of Clinical Oncology2026. p. 8503.

5. Shaw AT, Gandhi L, Gadgeel S, Riely GJ, Cetnar J, West H, et al. Alectinib in ALK-positive, crizotinib-resistant, non-small-cell lung cancer: a single-group, multicentre, phase 2 trial. Lancet Oncol. 2016;17(2):234–42.

6. Sampson J, Richards MW, Choi J, Fry AM, Bayliss R. Phase-separated foci of EML4-ALK facilitate signalling and depend upon an active kinase conformation. EMBO Rep. 2021:e53693.

7. Tulpule A, Guan J, Neel DS, Allegakoen HR, Lin YP, Brown D, et al. Kinase-mediated RAS signaling via membraneless cytoplasmic protein granules. Cell. 2021;184(10):2649–64.

8. Dardaei L, Wang HQ, Singh M, Fordjour P, Shaw KX, Yoda S, et al. SHP2 inhibition restores sensitivity in ALK-rearranged non-small-cell lung cancer resistant to ALK inhibitors. Nat Med. 2018;24(4):512–7.

9. Yun MR, Choi HM, Lee YW, Joo HS, Park CW, Choi JW, et al. Targeting YAP to overcome acquired resistance to ALK inhibitors in ALK-rearranged lung cancer. EMBO Mol Med. 2019;11(12):e10581.

10. Tanizaki J, Okamoto I, Okabe T, Sakai K, Tanaka K, Hayashi H, et al. Activation of HER family signaling as a mechanism of acquired resistance to ALK inhibitors in EML4-ALK-positive non-small cell lung cancer. Clinical Cancer Research : an Official Journal of the American Association for Cancer Research. 2012.

11. Katayama R, Shaw AT, Khan TM, Mino-Kenudson M, Solomon BJ, Halmos B, et al. Mechanisms of acquired crizotinib resistance in ALK-rearranged lung Cancers. Science translational medicine. 2012;4(120):120ra17.

12. Katayama Y, Yamada T, Tanimura K, Tokuda S, Morimoto K, Hirai S, et al. Adaptive resistance to lorlatinib via EGFR signaling in ALK-rearranged lung cancer. NPJ Precis Oncol. 2023;7(1):12.

13. Tanimura K, Yamada T, Okada K, Nakai K, Horinaka M, Katayama Y, et al. HER3 activation contributes toward the emergence of ALK inhibitor-tolerant cells in ALK-rearranged lung cancer with mesenchymal features. NPJ Precis Oncol. 2022;6(1):5.

14. Sampson J, Ju HM, Zhang N, Yeoh S, Choi J, Bayliss R. Targeting ERBB3 and AKT to overcome adaptive resistance in EML4-ALK-driven non-small cell lung cancer. Cell death & disease. 2024;15(12):912.

15. Rauch N, Rukhlenko OS, Kolch W, Kholodenko BN. MAPK kinase signalling dynamics regulate cell fate decisions and drug resistance. Curr Opin Struct Biol. 2016;41:151–8.

16. Fröhlich F, Gerosa L, Muhlich J, Sorger PK. Mechanistic model of MAPK signaling reveals how allostery and rewiring contribute to drug resistance. Mol Syst Biol. 2023;19(2):e10988.

17. Chen WW, Schoeberl B, Jasper PJ, Niepel M, Nielsen UB, Lauffenburger DA, et al. Input-output behavior of ErbB signaling pathways as revealed by a mass action model trained against dynamic data. Mol Syst Biol. 2009;5:239.

18. Yamazaki S, Lam JL, Zou HY, Wang H, Smeal T, Vicini P. Mechanistic understanding of translational pharmacokinetic-pharmacodynamic relationships in nonclinical tumor models: a case study of orally available novel inhibitors of anaplastic lymphoma kinase. Drug Metab Dispos. 2015;43(1):54–62.

19. Vander Velde R, Yoon N, Marusyk V, Durmaz A, Dhawan A, Miroshnychenko D, et al. Resistance to targeted therapies as a multifactorial, gradual adaptation to inhibitor specific selective pressures. Nat Commun. 2020;11(1):2393.

20. Christopoulos P, Endris V, Bozorgmehr F, Elsayed M, Kirchner M, Ristau J, et al. EML4-ALK fusion variant V3 is a high-risk feature conferring accelerated metastatic spread, early treatment failure and worse overall survival in ALK(+) non-small cell lung cancer. International journal of cancer. 2018;142(12):2589–98.

21. Gonzalez-Martinez D, Roth L, Mumford TR, Guan J, Le A, Doebele RC, et al. Oncogenic EML4-ALK assemblies suppress growth factor perception and modulate drug tolerance. Nature communications. 2024;15(1):9473.

22. Storn R, Price K. Differential Evolution – A Simple and Efficient Heuristic for global Optimization over Continuous Spaces. 1997;11(4):341–59.

23. Gainor JF, Varghese AM, Ou SH, Kabraji S, Awad MM, Katayama R, et al. ALK rearrangements are mutually exclusive with mutations in EGFR or KRAS: an analysis of 1,683 patients with non-small cell lung cancer. Clinical cancer research : an official journal of the American Association for Cancer Research. 2013;19(15):4273–81.

24. Gainor JF, Dardaei L, Yoda S, Friboulet L, Leshchiner I, Katayama R, et al. Molecular Mechanisms of Resistance to First-and Second-Generation ALK Inhibitors in ALK-Rearranged Lung Cancer. Cancer Discov. 2016;6(10):1118–33.

25. Kim M, Ju H-m, Song J-y, Sampson J, Bayliss R, Choi J. HER3 overexpression: a predictive marker for poor prognosis in advanced ALK-positive non-small cell lung cancer treated with ALK inhibitors. Translational Lung Cancer Research. 2024;13(2226-4477).

26. Miyawaki M, Yasuda H, Tani T, Hamamoto J, Arai D, Ishioka K, et al. Overcoming EGFR Bypass Signal-Induced Acquired Resistance to ALK Tyrosine Kinase Inhibitors in ALK-Translocated Lung Cancer. Molecular cancer research : MCR. 2017;15(1):106–14.

27. Hatakeyama M, Kimura S, Naka T, Kawasaki T, Yumoto N, Ichikawa M, et al. A computational model on the modulation of mitogen-activated protein kinase (MAPK) and Akt pathways in heregulin-induced ErbB signalling. The Biochemical journal. 2003;373(Pt 2):451–63.

28. Birtwistle MR, Hatakeyama M, Yumoto N, Ogunnaike BA, Hoek JB, Kholodenko BN. Ligand-dependent responses of the ErbB signaling network: experimental and modeling analyses. Mol Syst Biol. 2007;3:144.

29. Schoeberl B, Eichler-Jonsson C, Gilles ED, Müller G. Computational modeling of the dynamics of the MAP kinase cascade activated by surface and internalized EGF receptors. Nat Biotechnol. 2002;20(4):370–5.

30. Qin Z, Sun H, Yue M, Pan X, Chen L, Feng X, et al. Phase separation of EML4–ALK in firing downstream signaling and promoting lung tumorigenesis. Cell Discov. 2021;7, 33.

31. David Gonzalez-Martinez TRM, Delaney Wilde, Sofia Wissert, Yuzhi (Carol) Gao EB, Richard Kriwacki, Elizabeth Rhoades, Lukasz J., Bugaj. Low-order assemblies drive oncogenic RTK fusion signaling without condensation. BioRxiv; 2025.

32. Rozakis-Adcock M, McGlade J, Mbamalu G, Pelicci G, Daly R, Li W, et al. Association of the Shc and Grb2/Sem5 SH2-containing proteins is implicated in activation of the Ras pathway by tyrosine kinases. Nature. 1992;360(6405):689–92.

33. Ahmed SBM, Prigent SA. Insights into the Shc Family of Adaptor Proteins. J Mol Signal. 2017;12:2.

34. Fröhlich F, Kessler T, Weindl D, Shadrin A, Schmiester L, Hache H, et al. Efficient Parameter Estimation Enables the Prediction of Drug Response Using a Mechanistic Pan-Cancer Pathway Model. Cell Systems. 2018;7(6):567–79.e6.

35. Kemmer S, Berdiel-Acer M, Reinz E, Sonntag J, Tarade N, Bernhardt S, et al. Disentangling ERBB Signaling in Breast Cancer Subtypes-A Model-Based Analysis. Cancers (Basel). 2022;14(10).

36. Imoto H, Yamashiro S, Okada M. A text-based computational framework for patient -specific modeling for classification of cancers. iScience. 2022;25(3):103944.

37. Arakane K, Imoto H, Ormersbach F, Okada M. Extending BioMASS to construct mathematical models from external knowledge. Bioinform Adv. 2024;4(1):vbae042.

38. Byrne GD, Hindmarsh AC. A Polyalgorithm for the Numerical Solution of Ordinary Differential Equations. ACM Trans Math Softw. 1975;1(1):71–96.

39. Olayioye MA, Neve RM, Lane HA, Hynes NE. The ErbB signaling network: receptor heterodimerization in development and cancer. The EMBO journal. 2000;19(13):3159–67.

40. Kraft D. A software package for sequential quadratic programming. Forschungsbericht-Deutsche Forschungs-und Versuchsanstalt fur Luft-und Raumfahrt. 1988.

41. Virtanen P, Gommers R, Oliphant TE, Haberland M, Reddy T, Cournapeau D, et al. SciPy 1.0: fundamental algorithms for scientific computing in Python. 2020;17(3):261–72.

42. Imoto H, Zhang S, Okada M. A Computational Framework for Prediction and Analysis of Cancer Signaling Dynamics from RNA Sequencing Data— Application to the ErbB Receptor Signaling Pathway. Cancers. 2020;12(10):2878.

43. Zhu C, Byrd RH, Lu P, Nocedal J. Algorithm 778: L-BFGS-B: Fortran subroutines for large-scale bound-constrained optimization. ACM Trans Math Softw. 1997;23(4):550–60.

